# A telomere-to-telomere genome assembly and agent-curated annotation of allotetraploid *Lespedeza davurica* illuminate rapid subgenome asymmetry and adaptive genome architecture

**DOI:** 10.64898/2026.12.03.771240

**Authors:** Yinlin Li, Juan Wang, Jiemin Zhang, Haoran Cai, Yuying Li, Zhicheng Jia, Fangshan Xia

## Abstract

Young allotetraploid plants illuminate how merged subgenomes diverge, yet high homeolog similarity and retrotransposon bursts confound assembly and annotation. Here we report the first gap-free telomere-to-telomere (T2T) reference genome in *Lespedeza* with an agent-curated annotation for allotetraploid *Lespedeza davurica* cv. ‘Jinnong No. 1’ (2n = 42, AABB), a drought-resilient dryland perennial forage legume. Combining cytogenetics with HiFi, ultra-long nanopore, Illumina, and Hi-C data resolved 21 pseudochromosomes totaling 1,242.84 Mb (scaffold N50 = 62.36 Mb; QV = 50.14; *k*-mer completeness = 98.85%), Gold-grade subgenome LAI (20.39 and 21.02), and all 42 telomeres. To fix polyploid annotation defects at scale, we developed AnnoLens, a GLM-5.3-flash vision-language agent governed by a deterministic rule engine. Across 20 benchmark loci, AnnoLens outperformed GSAman against an independent reference (mean CDS Jaccard 0.735 vs. 0.641; median 25 s vs. 177 s), refining 67,021 loci to 67,742 primary genes (83,898 transcripts; BUSCO 99.6% embryophyta_odb10, 99.3% fabales_odb12). Despite recent progenitor divergence (∼4.5 million years ago [Mya]) and allopolyploidization (4.5–0.7 Mya), subgenomes A (710.26 Mb) and B (532.58 Mb; fused chrB3) evolved <1 Mya LTR bursts, seven-tissue B-subgenome transcriptional dominance, and intra-nuclear centromere bifurcation (11 F1/F3 A cores with a 300-kb chrA4 hypomethylation dip vs. 4 F5 and 6 satellite-depleted *Gypsy* B cores). Scaffold-controlled comparison with desert *L. potaninii* (translocations reduced from 206 Mb to 2.7 Mb) isolated ancestral flavonoid expansions, chrB3/chrB5 inversions, NLR turnover, and a chrA6 *HSP20* cluster, advancing polyploid biology and dryland forage breeding.

## Introduction

Global aridification and grassland degradation increasingly demand drought-resilient, low-input perennial forage legumes that couple deep rooting, biological nitrogen fixation, soil stabilization, and high nutritional value. Across East Asian semi-arid steppes and the Loess Plateau, locally adapted indigenous forage legumes serve regional priorities for dryland ecosystem restoration and climate-resilient pastoral agriculture, yet their genomic and molecular-breeding infrastructure lags far behind major grain crops. *Lespedeza davurica* (Laxm.) Schindl. (2n = 42, AABB), a perennial shrubby legume in tribe Desmodieae rich in forage protein and antioxidant flavonoids, is a keystone species for semi-arid pasture improvement and dryland revegetation, and its bred cultivar ‘Jinnong No. 1’ provides elite germplasm for dissecting drought resilience and forage-quality traits.

Beyond its agricultural and ecological importance, *Lespedeza* offers a compelling natural system for studying early polyploid genome evolution. Most species in the genus are diploids (2n = 20 or 22), whereas *L. davurica* and its desert-adapted relative *L. potaninii* (Yan *et al*., 2024) are young allotetraploids uniting an 11-chromosome A subgenome and a 10-chromosome B subgenome. In established polyploids, merged subgenomes often diverge in size, transposable element (TE) burden, centromeric repeat composition, and homeolog expression dominance (Bian *et al*., 2026; Yan *et al*., 2024). In neo-allopolyploids whose progenitors diverged only a few million years ago, however, fundamental questions remain unresolved: how rapidly do cohabiting subgenomes initiate coordinated asymmetry across chromosome fusion, retrotransposon bursts, centromeric satellite turnover, and tissue-wide transcriptional regulation, and which structural rearrangements or copy-number shifts underlie ecological divergence between semi-arid steppe and desert habitats?

Addressing both dryland-forage genetics and young-allopolyploid evolution confronts two coupled methodological barriers. First, extreme homozygosity in selfing neo-allopolyploids obscures conventional heterozygous *k*-mer peaks while extensive A–B homeolog identity leads standard haplotype-purging assemblers to collapse conserved double-copy tracts or propagate scaffolding misjoins across assembly gaps. Second, even with contiguous scaffolds, automated gene integrators such as EVidenceModeler (EVM; Haas *et al*., 2008) accumulate thousands of truncated, fused, split, or missing homeologous models, whereas manual genome-browser curation in tools such as Apollo (Dunn *et al*., 2019) or GSAman is too slow to scale across complex polyploid proteomes.

To address these biological, agricultural, and methodological questions without compromising structural accuracy, we designed an integrated strategy centered on *L. davurica* cv. ‘Jinnong No. 1’. First, we combined mitotic cytogenetics, flow-cytometry genome-size calibration, and homozygosity-aware multi-platform ultra-long-read sequencing to test whether disabling purging enables the first gap-free telomere-to-telomere (T2T) nuclear reference genome in *Lespedeza*. Second, we implemented and evaluated an evidence-constrained visual-agent curation workflow that separates multimodal inspection from a deterministic rule engine forbidding coordinate invention, aiming to resolve polyploid structural defects at genome scale. Third, we tested whether subgenomes A and B have already established synchronized asymmetry across dysploid fusion, LTR bursts, centromere satellite divergence, 5mC methylation, and multi-tissue expression. Finally, by pairing dated legume phylogenomics with strict comparator scaffolding and read-depth controls against *L. potaninii*, we sought to define the shared allopolyploid origin and isolate verified structural and copy-number architectures underlying dryland perennial-forage adaptation.

## Results

### 1. Telomere-to-telomere genome assembly of inbred allotetraploid *L. davurica*

To define the ploidy constitution and cytological architecture of the dryland perennial forage legume *L. davurica* cv. ‘Jinnong No. 1’ (Fig. 1a), we first conducted mitotic metaphase cytogenetics, confirming a somatic chromosome complement of 2n = 2(10 + 11) = 42 with karyotype formula 24m + 14sm + 4st(2SAT) (Fig. 1b; Fig. S1; Supplementary Table S1). Measured karyotypic indices matched Stebbins asymmetry type 2B (fundamental number N.F. = 80; longest-to-shortest ratio L/S = 2.15; asymmetry index AI = 62.78%; relative length constitution 6L + 12M2 + 22M1 + 2S), with subtelocentric pair #20 bearing secondary satellites (2SAT). We further measured nuclear DNA content by flow cytometry, which showed a mean FL4 fluorescence peak of 127.29 versus 100.32 for the reference control (ratio 1.269), establishing a haploid (1C) genome size of 1.262 Gb (Fig. S2; Supplementary Table S1).

**Figure 1.**
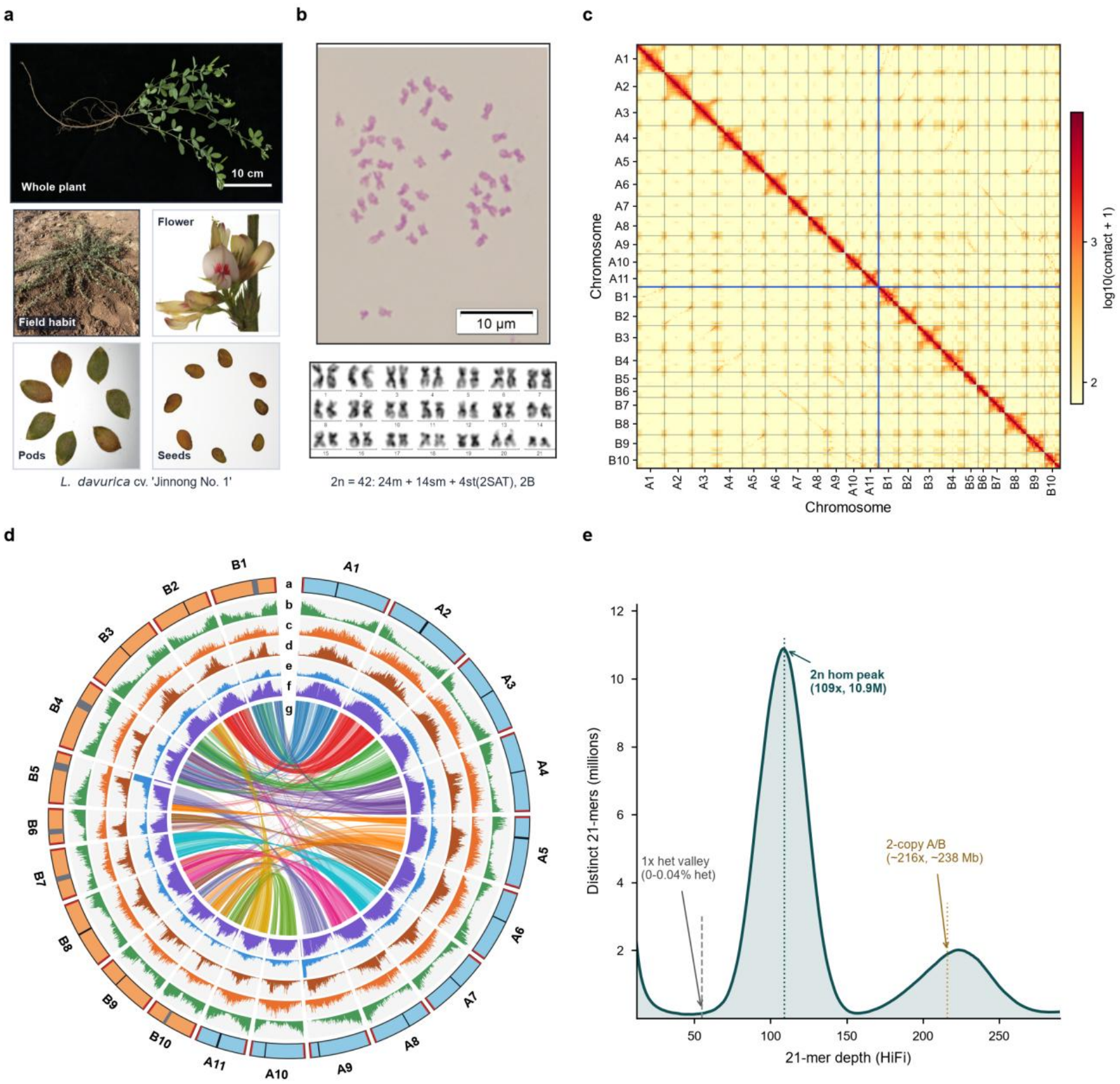
Cytogenetic karyotype, chromatin interaction, multi-track genome landscape, and *k*-mer profile of *Lespedeza davurica* cv. ‘Jinnong No. 1’. **(a)** Morphology of *L. davurica* cv. ‘Jinnong No. 1’, showing the whole plant with deep taproot (scale bar, 10 cm), field growth habit, papilionaceous flowers, pubescent pods, and mature seeds. **(b)** Mitotic metaphase chromosome spread (upper; scale bar, 10 μm) and 21-pair karyogram (lower) confirming 2n = 2(10 + 11) = 42 chromosomes (24m + 14sm + 4st[2SAT], Stebbins type 2B). **(c)** Genome-wide 1-Mb Hi-C contact matrix showing sharp intra-chromosomal diagonals and clean A/B subgenome separation. **(d)** Circos overview of the 21 chromosomes (subgenome A: chrA1–A11; subgenome B: chrB1–B10). Concentric tracks from outer to inner display chromosome structure (a: blue A, orange B, black satellite plus *Gypsy* centromere, gray *Gypsy*-only centromere, red terminal telomere caps), gene density (b), *LTR/Copia* (c), *LTR/Gypsy* (d), GC content (e), and HiFi CpG 5mC methylation (f) in 500-kb windows, with inner ribbons (g) linking A–B collinear blocks (≥15 gene pairs) colored by subgenome A chromosome. **(e)** HiFi 21-mer frequency spectrum illustrating near-zero heterozygosity (1× valley, 0–0.04%), the homozygous 2n peak (∼109×), and the double-copy A/B homeolog shoulder (∼216×, ∼238 Mb).

Building on this 1.262-Gb baseline, we generated 136.1 Gb of PacBio Revio HiFi reads (∼108×; N50 = 21.2 kb, Q33), 80.0 Gb of QITAN ultra-long nanopore pass reads (∼63×; N50 = 72 kb, including 58.1 Gb ≥100 kb and longest read 1.05 Mb), 159.5 Gb of Illumina paired-end reads (∼126×), and ∼133 Gb of Hi-C reads (∼105×) from the same individual, alongside ∼62 Gb of seven-tissue RNA-seq (root, stem, leaf, pod, flower, fruit, and seedling) and 8.1 Gb of full-length Iso-Seq transcripts (Supplementary Table S1). A 21-mer survey subsequently revealed the diagnostic signature of an inbred young allotetraploid (Fig. 1e; Fig. S3; Supplementary Note S1): because *L. davurica* cv. ‘Jinnong No. 1’ exhibits near-zero heterozygosity (0–0.04% in HiFi; 0.10–0.17% in Illumina), loss of the 1× heterozygous valley caused unguided GenomeScope modeling to misassign the ∼109× homozygous 2n peak as a haploid 1n peak. Constraining haploid coverage bounds recovered 1C estimates of 1.00–1.07 Gb (reflecting repeat *k*-mer truncation relative to flow cytometry) alongside ∼238 Mb (22.1% of *k*-mer mass) at double depth (∼216×), corresponding to conserved homeologous and repetitive tracts shared between subgenomes A and B (Supplementary Table S1).

To prevent haplotype purging from eroding these conserved ∼238-Mb double-copy regions under near-zero heterozygosity, we co-assembled HiFi, QITAN ultra-long, and Hi-C reads in hifiasm with purging disabled. The primary assembly comprised 236 contigs totaling 1,263.4 Mb (contig N50 = 59.60 Mb), matching the 1.262-Gb flow-cytometry measurement within 0.1%, with 22 contigs ≥10 Mb accounting for 1,239.8 Mb (98.1%) and 13 already spanning telomere to telomere. Hi-C scaffolding with YaHS, corroborated against HapHiC, GPhase, 500-kb contact matrices, and ≥100 kb spanning nanopore reads (Supplementary Note S1), anchored these 22 contigs cleanly into 21 pseudochromosomes (chrA1–A11 and chrB1–B10), bridging the single initial break on chrA1 across its centromeric repeat array using 22,652 terminal Hi-C pairs and ultra-long reads. Base polishing and telomere extension yielded the first gap-free T2T nuclear reference genome in *Lespedeza*, comprising 21 pseudochromosomes totaling 1,242,843,246 bp (1,242.84 Mb; scaffold N50 = 62.36 Mb; GC = 34.05%), plus 78 unplaced nuclear scaffolds (10.10 Mb) (Table 1; Supplementary Tables S1 and S2). Whole-genome 1-Mb Hi-C contact matrices displayed sharp intra-chromosomal diagonals without large-scale misjoins and clean A/B subgenome separation (Fig. 1c). In parallel, the multi-track Circos overview (tracks a–g) revealed clear compartmentalization from gene-rich euchromatic arms into *LTR/Copia*- and *LTR/Gypsy*-enriched, GC- and 5mC-elevated pericentromeres, alongside extensive internal A–B syntenic ribbons (Fig. 1d). Canonical (TTTAGGG)n telomeric repeat arrays were resolved at all 42 chromosome termini across the 21 pseudochromosomes, ranging from 10,347 bp (chrA1L) to 20,489 bp (chrA9R) with a median length of 14.27 kb (Fig. S4; Supplementary Table S2).

**Table 1.** Summary of genome assembly and curated annotation for allotetraploid *Lespedeza davurica* cv. ‘Jinnong No. 1’.

| **Feature** | **Whole genome** | **Subgenome A** | **Subgenome B** |
|---|---|---|---|
| Haploid chromosome number | 21 (2n = 42) | 11 | 10 |
| Assembled chromosome length (Mb)<sup>a</sup> | 1,242.84 | 710.26 | 532.58 |
| Scaffold / contig N50 (Mb) | 62.36 / 59.60 | — | — |
| Telomeres resolved | 42 / 42 | 22 / 22 | 20 / 20 |
| Base accuracy (QV) / *k*-mer completeness (%)<sup>b</sup> | 50.14 / 98.85 | — | — |
| LTR Assembly Index (LAI)<sup>c</sup> | 20.71 | 20.39 | 21.02 |
| Transposable elements (%) | 57.95 | 61.67 | 52.98 |
| Tandem repeats (%) | 3.67 | 3.69 | 3.63 |
| Primary protein-coding genes | 67,742 | 34,384 | 33,358 |
| Proteome BUSCO completeness (%)<sup>d</sup> | 99.6 / 99.3 | 96.7 / 96.8 | 97.5 / 97.5 |

<sup>a</sup> Assembled physical length across the 21 nuclear pseudochromosomes (excluding 78 unplaced nuclear scaffolds totaling 10.10 Mb; Supplementary Tables S1 and S2).
<sup>b</sup> Conservative Illumina-only Merqury QV and *k*-mer completeness (hybrid Illumina+HiFi QV = 73.10, *k*-mer completeness 99.35%).
<sup>c</sup> Monoploid EDTA-masked LAI per subgenome (whole-genome value denotes the subgenome mean; ≥20 indicates Gold-grade continuity; Supplementary Table S1).
<sup>d</sup> Evaluated on the longest isoform per gene against embryophyta\_odb10 / fabales\_odb12 (assembly-level compleasm completeness against fabales\_odb12 is 99.60%; Supplementary Table S1). Detailed sequencing statistics, mitotic karyotype measurements, isoform counts, and functional annotations are provided in Supplementary Tables S1–S3.

To independently evaluate base-level accuracy and repeat continuity across the nuclear reference, we applied multiple reference-free assembly benchmarks (Table 1; Supplementary Tables S1 and S2). Merqury consensus quality values reached 50.14 (98.85% *k*-mer completeness) on Illumina *k*-mers alone and 73.10 (99.35% *k*-mer completeness) on hybrid Illumina and HiFi *k*-mers. Following the polyploid LTR Assembly Index (LAI) specification with complete EDTA non-redundant TE masking and monoploid subgenome partitioning (Ou *et al*., 2018; Supplementary Note S1), both subgenomes attained Gold-grade continuity, scoring 20.39 in subgenome A (chromosome arms 25.20) and 21.02 in subgenome B (arms 24.78) for a subgenome mean of 20.71 (Fig. S5; Supplementary Tables S1 and S2). Moreover, ≥100 kb ultra-long nanopore reads maintained uniform 16–17× median spanning coverage and 22.5–23.6× median read depth across all 21 chromosomes (Fig. S6), ruling out centromeric or pericentromeric collapse.

### 2. Multi-evidence gene prediction and AnnoLens visual curation recover polyploid gene structures and missing homeologs

At the genome sequence level, compleasm assessment against fabales_odb12 (7,843 conserved markers) detected 99.60% completeness across the 21 pseudochromosomes (2.09% single-copy, 97.51% duplicated, 0.03% fragmented, and 0.37% missing; Supplementary Table S1), confirming intact retention of homeologous gene space. To annotate protein-coding genes, we integrated transcriptomic, protein-homology, and *ab initio* evidence streams: EviAnn combined seven-tissue RNA-seq (HISAT2 and StringTie), Iso-Seq full-length transcripts (90,535 merged and 48,790 splice-filtered transcripts), and 81,691 *L. potaninii* protein alignments to predict 52,579 genes (57,326 transcripts; BUSCO v5.8.3 fabales_odb12 completeness 96.6%), while *ab initio* deep-learning prediction with Helixer produced 64,623 gene models; EVidenceModeler (EVM, weights 10:1) integrated both inputs into 67,021 initial primary loci, comprising 47,370 (70.7%) jointly supported by EviAnn and Helixer, 5,482 (8.2%) unique to EviAnn, and 14,159 (21.1%) unique to Helixer (plus 10 boundary loci; Fig. S7a; Supplementary Table S3). Yet this initial EVM set reached only 98.8% proteome completeness on fabales_odb12 (with 549 single-copy and 74 missing markers), and deterministic auditing flagged 8,893 low-confidence loci carrying incomplete ORFs, missing UTRs, coding truncations, neighbor fusions, or split gene fragments. Although interactive genome browsers such as GSAman can repair such errors manually, locus-by-locus editing consumes minutes per gene and cannot scale across polyploid proteomes.

To achieve curator-grade accuracy at genome scale, we developed AnnoLens, an evidence-driven neuro-symbolic curation system combining five modular components (Evidence, Packet, Agent, Engine, and Proposals; Fig. 2a). For each flagged locus or unannotated expressed interval, AnnoLens renders a multi-track evidence packet alongside structured transcript, miniprot homology, and splice-read tables. A vision-language agent powered by GLM-5.3-flash executes a six-step verification loop (Open, View, Build, Read check, Decide, Validate), while a deterministic rule engine forbids direct coordinate generation, restricts every candidate edit to observed transcript chains or intact protein projections, enforces complete ORFs with canonical splice junctions (GT–AG, GC–AG, or AT–AC) and zero neighbor overlaps, and blocks coding truncation relative to dominant cross-tissue ORFs.

**Figure 2.**
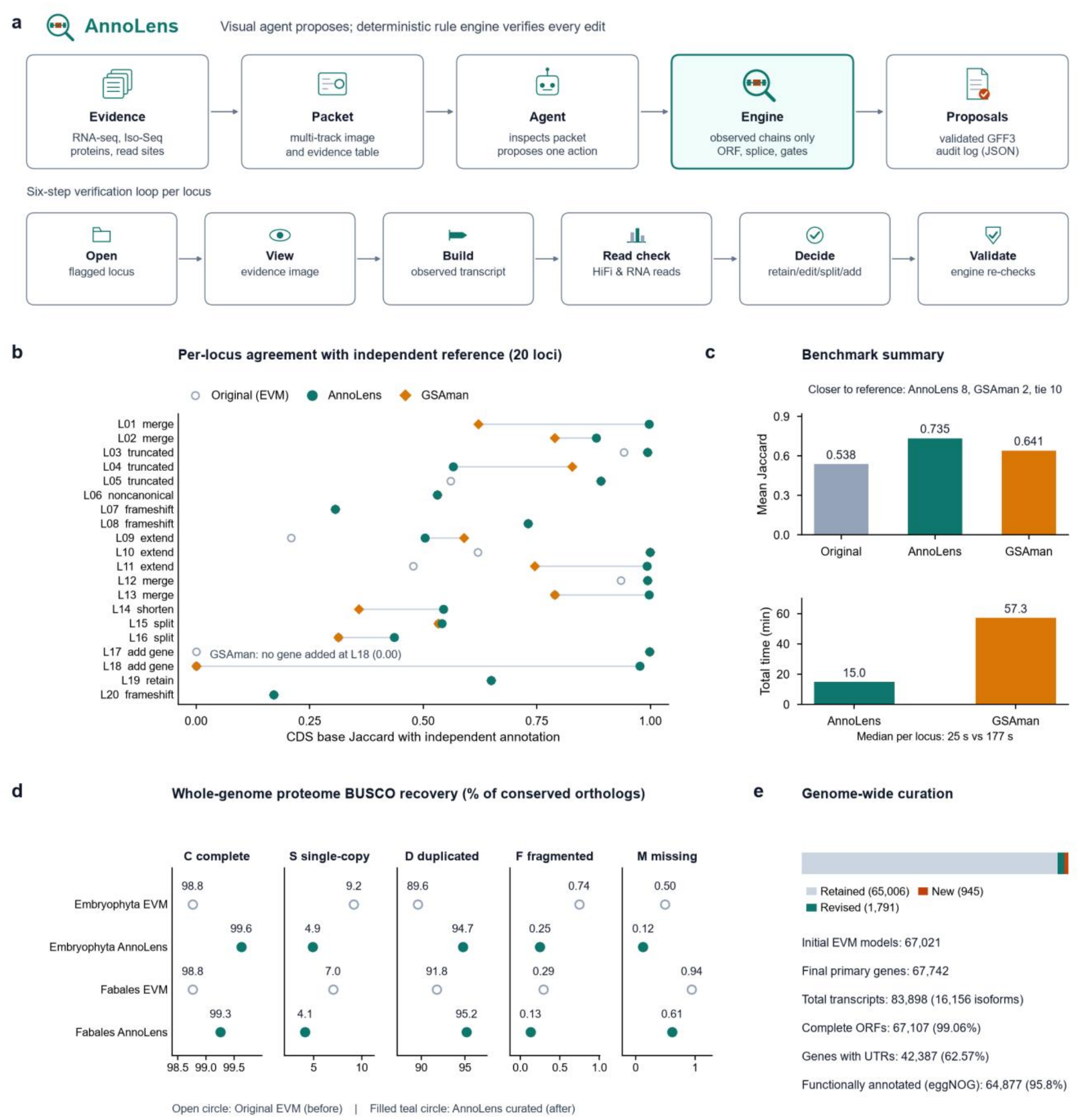
Engine-constrained visual agent curation with AnnoLens improves gene-model accuracy and recovers allotetraploid homeologs. **(a)** AnnoLens modular pipeline (Evidence, Packet, Agent, Engine, Proposals) and six-step locus verification loop (Open, View, Build, Read check, Decide, Validate). **(b)** Per-locus CDS base-level Jaccard agreement with an independent reference annotation across 20 loci spanning nine error classes for original EVM models, AnnoLens, and GSAman. **(c)** Win/tie tallies, mean CDS Jaccard overlap (0.538, 0.735, 0.641), total curation time (15.0 min vs. 57.3 min), and median time per locus (25 s vs. 177 s). **(d)** Whole-genome proteome BUSCO v5.8.3 profiles (complete C, single-copy S, duplicated D, fragmented F, missing M; longest isoform per gene) before and after curation, illustrating recovery of duplicated homeologs. **(e)** Genome-wide gene accounting from 67,021 EVM loci to 67,742 final primary genes and structural completeness metrics. (Initial evidence integration, gene-structure distributions, and functional annotation coverage are shown in Fig. S7; subgenome-resolved gene and BUSCO gains are detailed in Fig. S9.)

We further benchmarked AnnoLens against curation in the GSAman graphical browser across 20 representative *L. davurica* loci covering nine structural error classes, using an independent conspecific annotation as a neutral comparator rather than absolute ground truth (Fig. 2b–c; Supplementary Table S3). Across individual loci, AnnoLens achieved higher coding-sequence (CDS) base-level Jaccard agreement at 8 loci versus 2 for GSAman, with 10 ties (Fig. 2b). Across the full benchmark summary (Fig. 2c), AnnoLens elevated mean CDS Jaccard overlap from 0.538 (original EVM) to 0.735, outperforming GSAman (0.641), while reducing total curation runtime from 57.3 min (median 177 s per locus) to 15.0 min (median 25 s per locus), an approximately sevenfold speed gain; although experienced human curators may edit individual loci faster in GSAman, manual interactive curation cannot scale to high-throughput genome-wide annotation.

Dissecting individual benchmark loci revealed why AnnoLens outperformed longest-ORF browser heuristics on complex polyploid structures (Supplementary Table S3). At both fused benchmark loci, GSAman’s longest-ORF tool failed to separate overlapping coding units on a shared transcript bundle, whereas AnnoLens split both cleanly using intact protein projections into independent models LdA01G010350 (211 aa) and LdA01G010360 (213 aa; from a 419-aa fusion) as well as LdA03G005580 (373 aa) and LdA03G005590 (580 aa; from a 684-aa fusion). At LdA03G027550, GSAman rejected merging two fragments because the longest plus-strand ORF omitted upstream exons, whereas AnnoLens restored the intact 362-aa locus (Jaccard 0.997 vs. 0.789). At the unannotated minus-strand locus LdB07G002320 (chrB7:3005389–3017988−), GSAman produced no valid gene model (Jaccard 0), whereas AnnoLens added the intact 302-aa gene (Jaccard 0.977); conversely, at LdA06G009240 and LdA04G016530, AnnoLens inspected raw read support and preserved genuine genomic frameshift flags rather than introducing artificial splice junctions.

Applied genome-wide across the 8,893 candidate loci, AnnoLens retained 65,006 EVM models, structurally revised 1,791 models, and added 945 newly expressed genes, yielding 67,742 primary protein-coding genes and 83,898 transcripts, including 16,156 alternative isoforms across 10,468 multi-isoform loci (Fig. 2e; Supplementary Note S2). Across these curated primary loci, mean gene length was 3,767.7 bp (median 2,786 bp), mean CDS length was 1,215.9 bp (median 1,005 bp), and genes averaged 5.12 exons (median 3; 14,763 single-exon genes, 21.8%), with mean exon and intron lengths of 310.5 bp and 503.2 bp (Fig. S7b). Overall, 67,107 primary genes (99.06%) encoded complete ORFs and 42,387 (62.57%) carried annotated UTRs, with balanced gains across subgenomes A (34,039 to 34,384, +345) and B (32,982 to 33,358, +376), forming crisp chromosome-arm gene-density bands reciprocal to TE and methylation tracks genome-wide (Fig. S8; Fig. S9). In parallel, proteome BUSCO v5.8.3 completeness (longest isoform per gene) converged closely toward the 99.60% genomic ceiling (Fig. 2d; Supplementary Table S3), rising from 98.8% to 99.6% on embryophyta_odb10 (cutting fragmented models from 12 to 4 and missing models from 8 to 2) and from 98.8% to 99.3% on fabales_odb12 (fragmented 23 to 10; missing 74 to 48). Accompanying drops in single-copy BUSCOs (148 to 79; 549 to 322) and gains in duplicated BUSCOs (1,446 to 1,529; 7,197 to 7,463) confirmed systematic recovery of missing A and B homeologs in both subgenomes (Fig. S9). Furthermore, combining InterProScan v5.78-109.0 (65,169 genes, 96.20%) and eggNOG-mapper v2.1.12 (64,877 genes, 95.77%) functionally annotated 66,436 primary genes (98.07%), spanning GO (51,195, 75.57%), Pfam (61,099, 90.19%), PANTHER (61,306, 90.50%), COG (60,610, 89.47%), InterPro (59,733, 88.18%), and KEGG pathways (19,694, 29.07%) (Fig. S7c; Supplementary Table S3), while TE intersection flagged 2,284 high-confidence and 3,098 medium-confidence TE-derived models for evolutionary filtering.

### 3. Asymmetric subgenome evolution: chrB3 fusion, recent LTR bursts, and B-subgenome transcriptional dominance

To trace how *L. davurica*’s cohabiting subgenomes diverged structurally early after polyploidization, we first compared the chromosome-scale architecture and collinearity of subgenomes A and B. Subgenome A (710.26 Mb, 11 chromosomes) spanned 177.68 Mb (+33.4%) more than subgenome B (532.58 Mb, 10 chromosomes) (Table 1; Supplementary Table S2). Intra-genomic synteny revealed clean 1:1 correspondence across 10 chromosome pairs (Fig. 3a); interestingly, however, chrB3 (71.48 Mb) aligned simultaneously to chrA3 and chrA11. To determine whether this rearrangement reflected a B-subgenome fusion or an A-subgenome fission, we anchored five-track GENESPACE synteny against the diploid outgroup *Phaseolus vulgaris* (n = 11; Fig. S10), confirming that chrB3 represents a derived fusion uniting ancestral chromosomes homeologous to chrA3 and chrA11. We further inspected synonymous substitution rates (*Ks*) across 22,559 to 24,312 collinear 1:1 A–B homeolog pairs, revealing a sharp A–B divergence peak at *Ks* = 0.030–0.0375 (mode 0.0375; median 0.0356– 0.0396) cleanly separated from the older papilionoid whole-genome duplication peak at *Ks* = 0.56– 0.61 (Fig. 3b; Supplementary Table S5).

**Figure 3.**
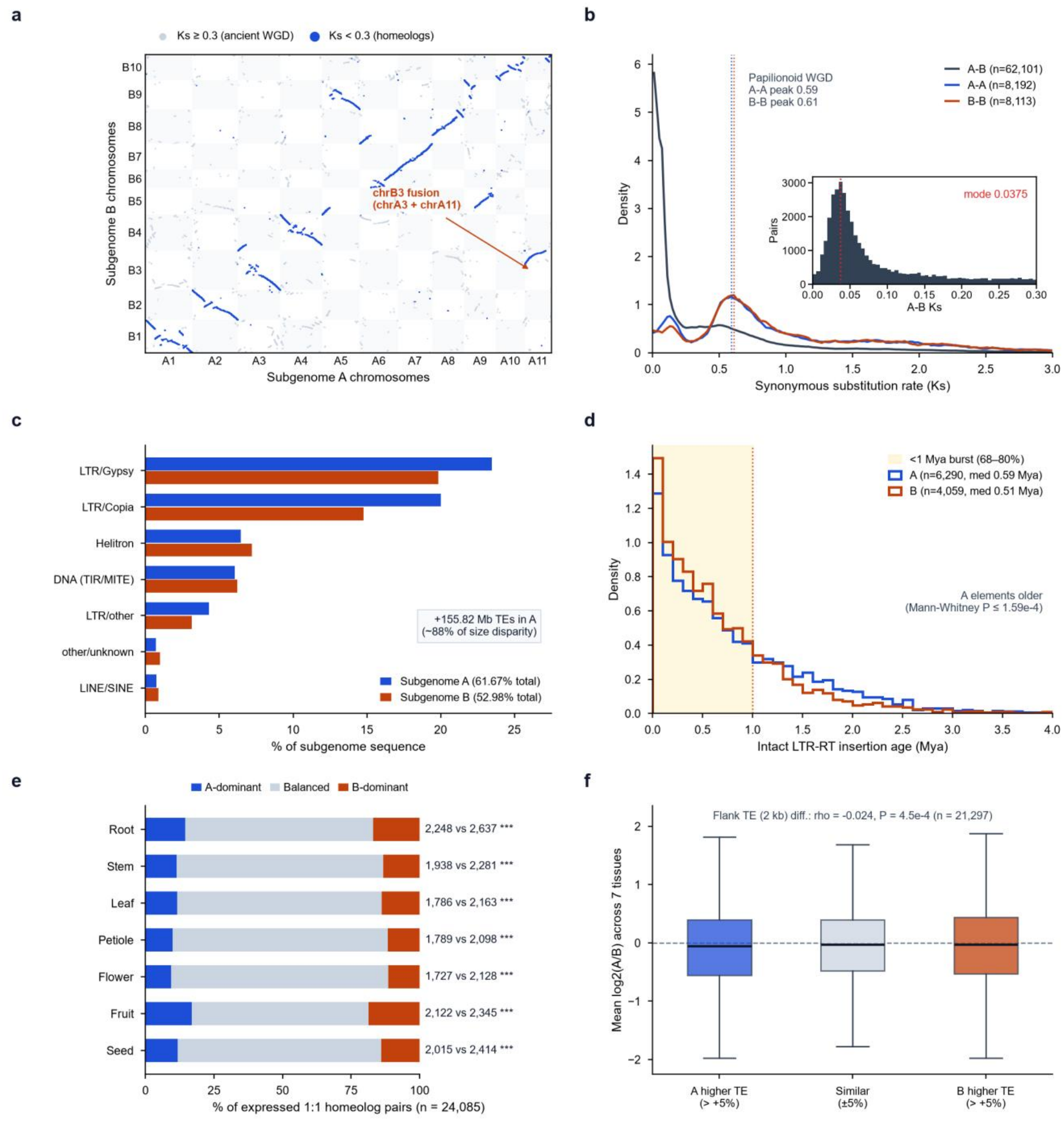
Coordinated karyotypic, transposable element, and transcriptional asymmetry between *L. davurica* subgenomes A and B. **(a)** Intra-genomic A–B collinear dotplot (*Ks* < 0.3 in blue vs. ancient WGD blocks in gray), highlighting the chrB3 fusion of ancestral chrA3 and chrA11. **(b)** Synonymous substitution rate (*Ks*) distributions for A–B homeologs and A–A/B–B paralogs, with the inset showing the recent A–B peak (mode = 0.0375). **(c)** Subgenome TE composition (61.67% in A vs. 52.98% in B), driven primarily by *LTR/Gypsy* and *LTR/Copia* expansion in A. **(d)** Insertion age distributions of intact full-length LTR retrotransposons across subgenomes A and B (<1 Mya burst shaded). **(e)** Seven-tissue homeolog expression dominance across 24,085 collinear 1:1 gene pairs showing significant B-subgenome bias in every tissue (, **P *< 0.001, two-sided binomial test).*** *(f) **Mean log******_2_(A/B) expression ratio across tissues stratified by 2-kb flanking TE density difference*.**

To identify the sequence drivers underlying the 177.68-Mb expansion of subgenome A relative to B, we quantified repeat classes across both subgenomes (Fig. 3c; Supplementary Table S4). Differential TE accumulation accounted for ∼88% of this size disparity, with TEs comprising 61.67% (437.99 Mb) of subgenome A versus 52.98% (282.16 Mb) of subgenome B (a net excess of 155.82 Mb). This divergence stemmed predominantly from LTR retrotransposons: *LTR/Copia* occupied 20.02% (142.22 Mb) and *LTR/Gypsy* occupied 23.46% (166.64 Mb) in A versus 14.79% (78.75 Mb) and 19.85% (105.73 Mb) in B, whereas DNA/TIR (∼6.1–6.2%) and *Helitron* (∼6.5–7.2%) fractions remained similar (Fig. 3c). Furthermore, dating intact full-length LTR retrotransposons (6,290 in A vs. 4,059 in B; density 8.86 vs. 7.62 per Mb; *μ* = 1.3 × 10^-8^) uncovered a pronounced amplification burst within the past 1 million years in both subgenomes (68.1–70.7% <1 Mya in A; 76.5–80.3% <1 Mya in B; Fig. 3d; Fig. S11). Notably, intact *Copia* and *Gypsy* elements in subgenome A displayed older median insertion ages (0.622 and 0.555 Mya) than those in B (0.520 and 0.465 Mya; Mann–Whitney *P* = 1.59 × 10^-13^ and *P* = 1.59 × 10^-4^), reflecting more protracted TE amplification in subgenome A.

To test whether structural and TE asymmetry extended to transcriptional regulation, we quantified RNA-seq expression across seven tissues using Salmon (mapping rates 90.55–95.74%; Supplementary Table S6). Inter-tissue Spearman correlation confirmed coherent organ-specific expression clustering across the seven-tissue atlas (Fig. S12), while subgenomes A and B exhibited similar tissue specificity (median *τ* = 0.429 vs. 0.424) and numbers of expressed genes (17,869– 21,358 with TPM ≥ 1 per subgenome across vegetative, floral, and seedling tissues; 14,302–14,431 in fruit). Interestingly, although subgenome A contained 1,026 more annotated genes, subgenome B contributed a slightly higher share of total transcript abundance in six of seven tissues (50.26–51.58%, except root at 48.50% B vs. 51.50% A). Across 24,085 collinear 1:1 A–B homeolog pairs, B-subgenome expression dominance (|log_2_FC| ≥ 1) significantly outnumbered A-subgenome dominance in all seven tissues (two-sided binomial test: *P* = 8.48 × 10^-4^ in fruit; *P* = 1.06 × 10^-10^ to 7.19 × 10^-7^ across root, stem, leaf, pod, flower, and seedling; Fig. 3e; Supplementary Table S6), with 1,356 consistently B-biased pairs versus 1,112 consistently A-biased pairs and 1,391 switching direction across tissues. Further correlation analysis showed that mean log_2_(A/B) expression ratios correlated negatively, though weakly, with 2-kb flanking TE density differences (Spearman *ρ* = −0.0241, *P* = 4.46 × 10^-4^, *n* = 21,297; Fig. 3f) and gene-body CpG methylation differences (*ρ* = −0.0169, *P* = 0.0139, *n* = 21,272), indicating that lower TE load partially underpins subgenome B’s transcriptional dominance across our baseline tissue atlas.

### 4. Subgenome-divergent centromere satellite evolution and 5mC methylation landscape

To examine how centromeric chromatin diverges between cohabiting subgenomes in a young allotetraploid, we integrated TRF tandem repeat clustering, pericentromeric *LTR/Gypsy* enrichment, gene-density depletion, and HiFi-derived 5mC methylation across 20,290,623 CpG sites to delineate putative centromeric cores and pericentromeric bounds on all 21 chromosomes (Fig. 4a; Fig. S13; Supplementary Tables S2 and S4). Tandem repeats accounted for 26.23 Mb (3.69%) of subgenome A and 19.34 Mb (3.63%) of subgenome B, including 9.75 Mb and 7.00 Mb of ≥100-bp satellite monomer arrays (Supplementary Table S4). Combining 500-kb 5mC heatmaps, all 42 terminal telomeres, pericentromeric intervals, and satellite-classified cores in a physical T2T karyogram (Fig. 4a), together with 100-kb multi-track verification across all 21 chromosomes (Fig. S13), yielded concordant centromere assignments.

**Figure 4.**
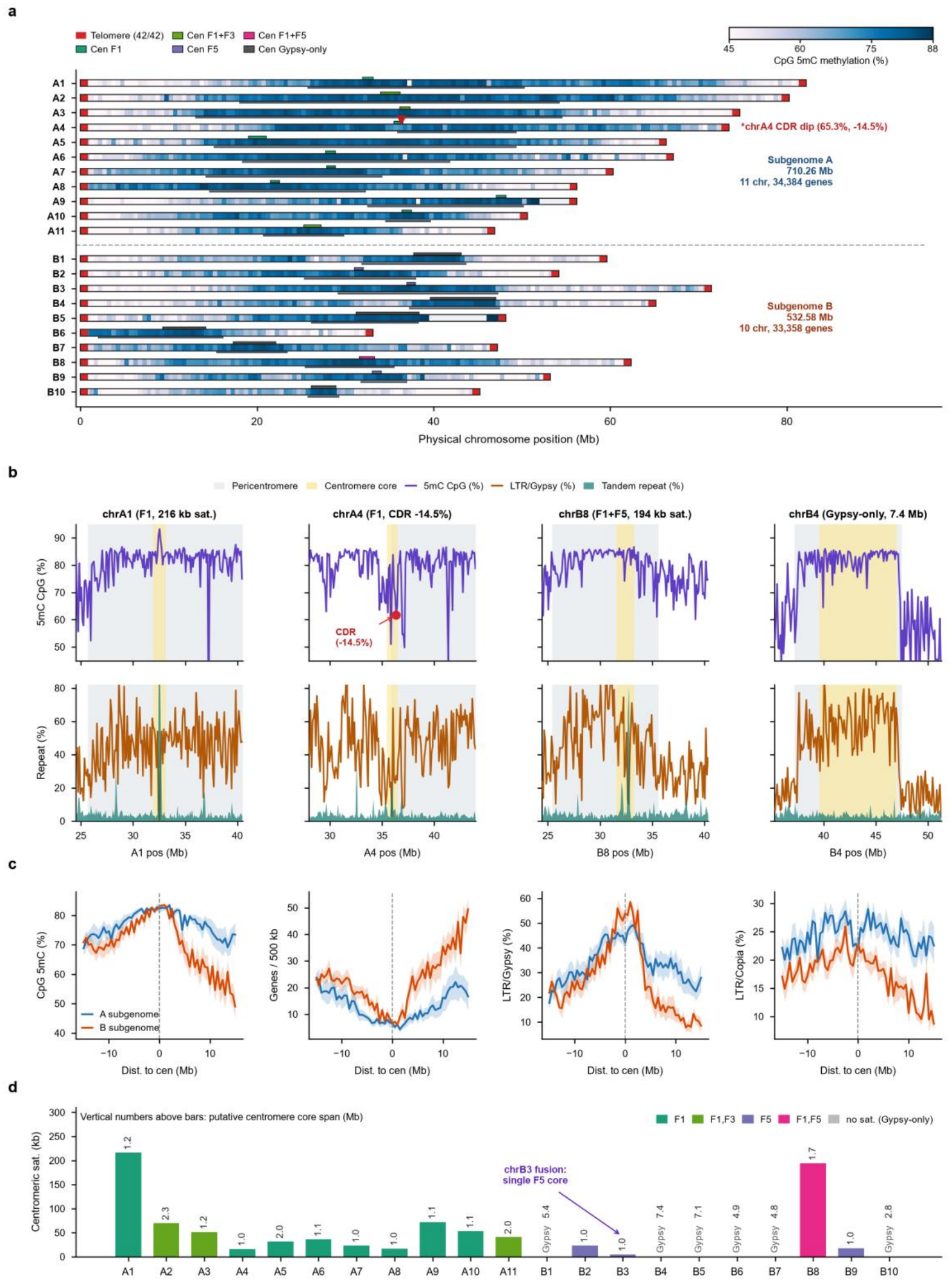
Subgenome-divergent centromere architecture and 5mC methylation landscape of *Lespedeza davurica*. **(a)** Physical 21-chromosome T2T structural ideogram displaying 500-kb CpG 5mC methylation heatmaps, all 42 terminal telomeres, pericentromeric spans (dark underlines), putative centromeric cores colored by satellite family (F1, F1+F3, F5, F1+F5, or *Gypsy*-only), and the chrA4 centromeric dip region (CDR: 65.3%, −14.5% vs. pericentromere). **(b)** High-resolution (100-kb window) profiles across ±8 Mb around centromeric midpoints for four representative centromere archetypes: chrA1 (F1, 216 kb satellite), chrA4 (F1 with localized CDR methylation dip), chrB8 (F1+F5, 194 kb), and chrB4 (*Gypsy*-only, 7.4 Mb). Upper tracks display HiFi CpG 5mC methylation (%); lower tracks show *LTR/Gypsy* (%) and tandem repeat (%). Shaded bands mark pericentromeric (gray) and centromeric core (yellow) intervals. **(c)** Centromere-centered meta-profiles (±15 Mb, 500-kb bins, mean ± s.e.m.) comparing subgenomes A and B across CpG 5mC methylation, gene density, *LTR/Gypsy*, and *LTR/Copia*. **(d)** Centromeric satellite array sizes (kb) and satellite families across all 21 chromosomes, with vertical labels showing putative centromeric core spans (Mb) and highlighting the single F5 core on fused chrB3. (All 42 terminal telomere lengths are detailed in Fig. S4.)

Strikingly, despite sharing a single nucleus for at most a few million years, subgenomes A and B exhibited sharply bifurcated centromere repeat architectures (Fig. 4a,d; Supplementary Table S2). Comparing centromeric satellite array sizes and core spans across all 21 chromosomes (Fig. 4d) showed that every chromosome in subgenome A harbored a satellite-rich core (16–216 kb) dominated by the F1 satellite family, with chrA2, chrA3, and chrA11 also containing F3 monomers. By contrast, only four B chromosomes retained detectable satellite arrays, carrying a subgenome-specific F5 family (chrB2, chrB3, and chrB9; 5–23 kb) or combined F1 and F5 arrays (chrB8; 194 kb). The remaining six B chromosomes (chrB1, chrB4, chrB5, chrB6, chrB7, and chrB10) lacked large satellite arrays and were defined instead by broad, hypermethylated *Gypsy*-enriched cores (2.8–7.4 Mb, with lower positional precision). Notably, fused chromosome chrB3 retained only a single compact F5 core (36.94–37.94 Mb; 5 kb satellite), indicating post-fusion elimination or inactivation of the second ancestral centromere.

To resolve fine-scale chromatin and repeat transitions across these structural classes, we profiled 100-kb windows across ±8 Mb around four representative centromere archetypes (Fig. 4b): chrA1 (canonical F1 satellite core, 216 kb), chrA4 (F1 core exhibiting a sharp internal methylation dip), chrB8 (F1+F5 hybrid satellite core, 194 kb), and chrB4 (broad 7.4-Mb *Gypsy*-only core lacking satellite monomers). Across genome-wide centromere-centered meta-profiles (±15 Mb, 500-kb bins; Fig. 4c), both subgenomes exhibited elevated CpG 5mC methylation across centromeric cores (81.7– 85.3%) and pericentromeres (75.2–81.4%) relative to euchromatic arms (52.4–67.1%), accompanied by reciprocal *LTR/Gypsy* enrichment and gene-density depletion, while subgenome A maintained consistently higher flanking *LTR/Copia* and *LTR/Gypsy* levels than subgenome B (Fig. 4c). Particularly intriguingly, the high-confidence chrA4 satellite core interrupted this hypermethylated plateau with a localized hypomethylation valley (69.6% mean over the 1.02-Mb core, dropping to 65.3% across a 300-kb centromere dip region [CDR] at 36.2–36.5 Mb, 14.5% below its 79.8% pericentromeric flank; Fig. 4a–b), matching epigenetic active-centromere signatures documented in *Arabidopsis* and *Medicago* (Wang *et al*., 2022; Shen *et al*., 2025).

### 5. Legume phylogenomics, allopolyploid origin, and adaptive structural and gene-family architecture

To determine the phylogenetic placement and polyploidization timing of *L. davurica*, we clustered subgenome-resolved proteomes of *L. davurica* and *L. potaninii* alongside five legume references (*Glycine max*, *Phaseolus vulgaris*, *Vigna radiata*, *Medicago truncatula*, *Lupinus angustifolius*) and two outgroups (*Arabidopsis thaliana*, *Vitis vinifera*). OrthoFinder assigned 349,681 of 375,495 proteins (93.1%) to 23,433 orthogroups, including 10,916 shared across all 11 lineages and 528 strict single-copy orthogroups (Fig. 5b; Supplementary Table S5), with >98% of *L. davurica* proteins clustered (98.1% in A and 98.4% in B) and only 41 (A) and 29 (B) subgenome-specific orthogroups. A partitioned maximum-likelihood timetree reconstructed from the 528 single-copy orthogroups (268,858 amino-acid sites; Fig. 5a) resolved every node with 100% ultrafast bootstrap support, placing *Lespedeza* sister to the *Glycine–Phaseolus–Vigna* clade and pairing subgenomes strictly by parental origin (*L. davurica* A with *L. potaninii* A, gCF = 94.9%; *L. davurica* B with *L. potaninii* B, gCF = 93.2%; *Lespedeza* clade gCF = 99.2%). Bayesian dating placed the *Lespedeza*–Phaseoleae divergence at 27.5 Mya (95% HPD 22.2–31.9 Mya), progenitor A–B divergence at 4.5 Mya (2.7–6.7 Mya), and speciation between *L. davurica* and *L. potaninii* at 0.69 Mya (0.38–1.06) in subgenome A and 0.65 Mya (0.35–1.01) in subgenome B, constraining both species to a single shared allopolyploid origin between 4.5 and 0.7 Mya. Collinear *Ks* distributions corroborated this timeline: intra- and inter-specific A–B pairs shared median *Ks* = 0.0356–0.0359, whereas inter-specific same-subgenome orthologs peaked at mode *Ks* = 0.0025 with roughly half carrying zero synonymous substitutions (15,701 pairs in A; 15,260 in B; Supplementary Table S5).

**Figure 5.**
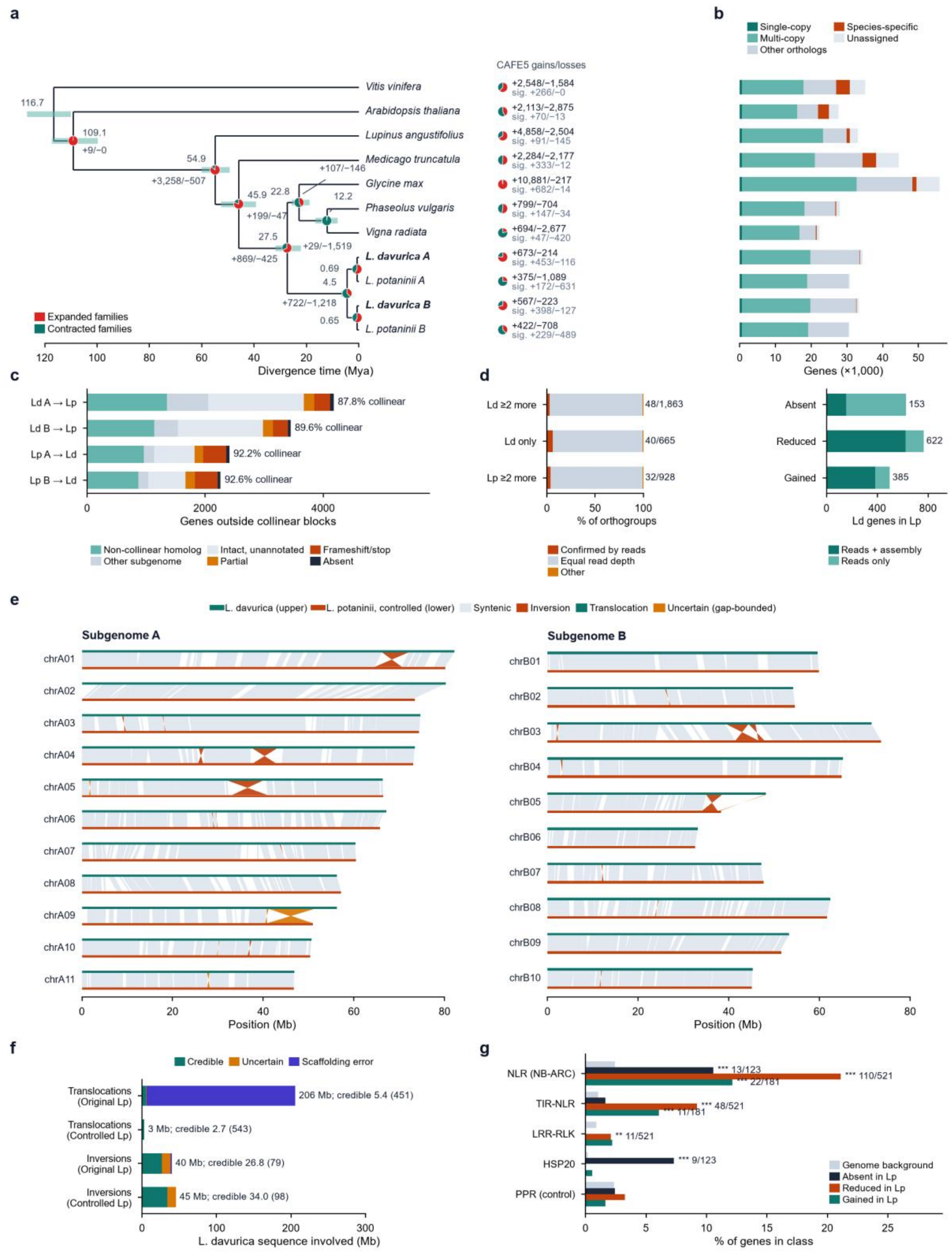
Evolutionary origin, gene-family dynamics, and verified structural variation of *Lespedeza davurica* in a legume framework. **(a)** Dated maximum-likelihood phylogeny across *L. davurica* (A and B subgenomes), *L. potaninii*, and seven angiosperms from 528 single-copy orthogroups, displaying divergence times (Mya) with 95% HPD bars and CAFE5 gene-family gain/loss pies. **(b)** OrthoFinder gene-family categories per lineage. **(c)** Classification of non-collinear genes distinguishing true sequence absence (∼0.3%) from unannotated intact loci in the comparator assembly. **(d)** Read-depth validation of orthogroup copy-number classes (left) and dual read-plus-assembly confirmed presence/absence and copy-number variants (right). **(e)** End-to-end synteny across all 21 chromosome pairs following comparator scaffolding quality control. **(f)** Apparent translocation and inversion spans before versus after scaffolding control. **(g)** Domain enrichment among non-TE copy-variable genes (one-sided Fisher’s exact test; PPR included as a negative control).

We further modeled gene-family expansion and contraction across 20,142 filtered families with CAFE5 (*λ* = 0.0052 per gene per million years), identifying 1,763 dynamically evolving families (*P* < 0.05; Fig. 5a node pies; Supplementary Table S5). Prior to speciation, the shared *Lespedeza* stem lineage experienced 722 expansions (98 significant) and 1,218 contractions (22 significant), prominently expanding flavonoid and phenylpropanoid enzymes including flavonoid 3′-hydroxylase (*CYP75B1*; 21 copies in *L. davurica* vs. 6 in soybean and 3 in common bean), *UGT79B* flavonol glycosyltransferases, BAHD acyltransferases, *CYP82C* P450s, *DTX15–17* MATE transporters, and WAK/CRK/RLP kinases. These stem-expanded families enriched *Arabidopsis*-transferred Gene Ontology terms for flavonoid biosynthesis (FDR = 0.014), phenylpropanoid biosynthesis (FDR = 0.020), and salicylic acid defense (FDR = 0.014), whereas enrichment against native eggNOG terms remained suggestive (lowest FDR = 0.086). However, pronounced terminal-branch asymmetry (453 and 398 apparent expansions on *L. davurica* tips) suggested potential confounding from comparator assembly and annotation gaps.

To separate genuine lineage divergence from comparator artefacts, we applied two orthogonal controls combining sequence alignment and scaffolding verification (Fig. 5c,e–f; Supplementary Note S3). First, classifying non-collinear genes by genomic protein alignment revealed that 87.8–89.6% of *L. davurica* genes were collinear and 3,060 apparent losses corresponded to intact unannotated loci in the *L. potaninii* assembly, leaving only 108 *L. davurica* genes (∼0.3%) lacking homologous sequence (Fig. 5c). Second, in structural comparisons (Fig. 5f), raw SyRI alignments detected 206 Mb of apparent translocations, whereas re-orienting gap-bounded contigs strictly using the comparator’s own telomere locations and Hi-C reads eliminated 11 interior telomere artefacts and collapsed apparent translocations to 2.7 Mb (Fig. 5f), restoring chromosome-wide end-to-end synteny across all 21 pairs (Fig. 5e).

Against this de-noised baseline, *L. davurica* retained 98 credible structural inversions totaling 34.0 Mb (Fig. 5f) alongside 2.74 million SNPs, 9,037 insertions, and 10,098 deletions ≥50 bp (813 affecting coding exons across 928 genes; 67.9% of 182.5 Mb unaligned sequence consisted of TEs). Seven large inversions exceeded 1 Mb (1.04–7.78 Mb, spanning 9–274 genes on chrA1, chrA4, chrA5, chrB3, and chrB5; Supplementary Table S5), each validated by 11–26 spanning HiFi reads across both breakpoints with at most one clipped read, including a 3.47-Mb chrB5 inversion spanning its centromeric core and two chrB3 inversions (4.69 and 1.43 Mb) flanking the chrB3 centromere. Simultaneously, mapping 50 million short-read pairs per species separated orthogroup copy-number classes cleanly by normalized depth (Fig. 5d, left), and dual read-depth plus assembly confirmation identified 153 absent, 622 reduced, and 385 gained genes in *L. potaninii* relative to *L. davurica* (Fig. 5d, right; Supplementary Table S5). Interestingly, excluding TE-associated models, domain enrichment across copy-variable genes (Fig. 5g; Supplementary Table S5) was strongly concentrated in NB-ARC disease-resistance receptors (110 of 521 reduced genes, 21% vs. 2.4% genome-wide, odds ratio OR = 11.6, *P* = 6 × 10^-69^, including 48 TIR-NLRs, OR = 10.4, *P* = 2 × 10^-30^), LRR-RLKs (OR = 2.4, *P* = 0.009), and a nine-gene *HSP20* tandem cluster on chrA6 (LdA06G021030–021180) retained in *L. davurica* (OR = 46, *P* = 2 × 10^-12^), whereas the comparably sized PPR negative-control family showed no enrichment (Fig. 5g). Minimal basal expression of this chrA6 *HSP20* cluster across unstressed tissues (0–5 TPM), together with conserved ABA and dehydrin homologs, nominates these loci as priority targets for drought- and heat-stress functional genetics.

## Discussion

### Solving the homozygosity–polyploidy collapse paradox and establishing a neuro-symbolic curation paradigm

Selfing young allopolyploids expose a coupled assembly–annotation vulnerability that standard pipelines rarely confront together: what we term the homozygosity–polyploidy collapse paradox. When self-fertilization drives allelic heterozygosity toward zero, conventional *k*-mer profilers lose their 1× heterozygous cue and underestimate ploidy, prompting standard haplotype-purging assemblers to mistake ∼238 Mb of genuine double-copy sequence shared between recently diverged subgenomes for redundant haplotigs; meanwhile, automated gene integrators propagate chimeric fusions, truncated coding models, and missing homeologs across nearly identical loci (Haas *et al*., 2008; Ranallo-Benavidez *et al*., 2020). By anchoring haploid *k*-mer bounds to flow-cytometry DNA content, disabling purging during HiFi and ultra-long co-assembly, and evaluating continuity with subgenome-monoploid EDTA masking rather than quick-mode polyploid pooling (Ou *et al*., 2018, 2019), our *L. davurica* cv. ‘Jinnong No. 1’ assembly delivers the first *Lespedeza* reference at the base-accuracy and telomeric continuity tier of flagship crop and legume T2T genomes (Chen *et al*., 2023; Zhang *et al*., 2023; Bian *et al*., 2026). This strategy establishes an actionable assembly template specifically for inbred allopolyploid crops and dryland perennial forage germplasms rather than outcrossing polyploids where allelic haplotype phasing remains required.

At the annotation layer, integrating EviAnn transcriptome-and-homology evidence with *ab initio* Helixer predictions in EVM lifted initial gene-space completeness to 98.8% yet still left thousands of defective models, and our benchmark against GSAman demonstrates a generalizable neuro-symbolic AI-for-Science paradigm for precision genomics. The decisive failure mode of free-form vision-language curation is not visual pattern recognition, but unconstrained coordinate generation and single-longest-ORF heuristics. By decoupling multimodal agent reasoning from a deterministic verification engine that forbids raw coordinate emission, materializes every candidate strictly from observed transcript chains or three-role-gated miniprot protein projections, enforces cross-tissue consensus anti-truncation checks, and emits hash-tracked non-destructive proposals, AnnoLens bridges high-throughput integrators and manual genome browsers such as Apollo (Dunn *et al*., 2019), elevating proteome BUSCO v5.8.3 completeness to 99.6%/99.3% and combined functional annotation to 98.07%. Two clear boundaries govern its transferability to other non-model species: first, loci lacking full transcript or homologous protein evidence remain conservatively flagged as unresolved rather than receiving predicted exons; second, as our pilot anchor audit showed, benchmarking polyploid curation tools requires strict full-length homolog filtering of reference comparators so intact recoveries are not penalized against truncated baselines (Supplementary Note S2).

### Synchronized karyotype–TE–transcriptome asymmetry rethinks local CpG spillover in neo-allopolyploids

Viewed across chromosome macrostructure, repeat dynamics, and multi-tissue transcription, subgenomes A and B have partitioned along coordinated evolutionary trajectories within only 0.7–4.5 Myr of polyploid coexistence. Five-track synteny anchored to diploid *Phaseolus vulgaris* (n = 11; Schmutz *et al*., 2014) resolves chrB3 as a derived fusion joining ancestral chrA3 and chrA11 homeologs rather than an A-subgenome fission, illustrating classical dysploid chromosome-number reduction coupled with centromere elimination to stabilize meiotic segregation (Schubert and Lysak, 2011). Nearly 88% of the 177.68-Mb subgenome size disparity derives from differential *LTR/Copia* and *LTR/Gypsy* amplification peaking within the past million years, while older median intact LTR insertion ages in subgenome A point to a dual origin combining higher pre-merger TE load in the diploid A progenitor with slower post-polyploidization clearance and sustained transposition.

Concurrently, subgenome B maintains a reproducible homeolog expression advantage across all seven tissues despite encoding 1,026 fewer genes than A, mirroring rapid subgenome dominance established in synthetic and natural *Mimulus* and *Brassica* allopolyploids (Edger *et al*., 2017; Bird *et al*., 2018; Cheng *et al*., 2018; Alger and Edger, 2020). Classical TE–epigenetic spillover models posit that dense TEs flanking genes in the larger subgenome spread repressive methylation into nearby promoters and suppress transcription. Although our genome-wide correlations between A/B expression bias and flanking TE density or gene-body CpG methylation carry the predicted negative sign, their small effect sizes (*ρ* = −0.0241 and −0.0169) challenge any single-factor CpG spillover explanation in *L. davurica*. Instead, our results support a hierarchical dominance model in which inherited *cis* and *trans* regulatory differences between the diploid progenitors establish an immediate transcriptional asymmetry upon genome merger, which is subsequently reinforced across tissues by 24-nt siRNA-directed CHH methylation, histone state remodeling, and local chromatin accessibility not directly captured by CpG profiling alone.

### Intra-nuclear centromere bifurcation as a putative subgenome-sorting barrier and conserved active-core logic

Comparative T2T studies in *Arabidopsis*, rice, soybean, and *Medicago* show that plant centromeres turn over rapidly via antagonistic cycles of satellite homogenization and centrophilic retrotransposon invasion (Naish *et al*., 2021; Wang *et al*., 2022; Wlodzimierz *et al*., 2023; Zhang *et al*., 2023; Bao *et al*., 2025; Shen *et al*., 2025). Within a single *L. davurica* nucleus, subgenomes A and B display an unusually crisp structural bifurcation: uniform F1/F3 satellite arrays across all 11 A chromosomes versus F5 or F1+F5 arrays in four B chromosomes (including a single compact F5 core retained on fused chrB3) and satellite-depleted, broad hypermethylated *Gypsy*-rich hubs across the remaining six B chromosomes. Alongside two complementary molecular origins (inherited centromere differentiation in the A and B progenitors versus accelerated post-merger *Gypsy* invasion disrupting tandem arrays in subgenome B), this divergence carries an intriguing functional implication: maintaining subgenome-specific centromeric repeat regimes within the same nucleus may act as a structural kinetochore-sorting barrier that dampens illegitimate homeologous pairing during early allopolyploid meiosis. Meanwhile, the sharp 300-kb hypomethylation dip inside the chrA4 F1 satellite core (−14.5% vs. pericentromeric flanks) extends the conserved centromere dip region (CDR) active-kinetochore signature from human and *Medicago* T2T centromeres into tribe Desmodieae (Altemose *et al*., 2022; Shen *et al*., 2025).

### Methodological reckoning for comparative genomics, two-tiered adaptation, and dryland-forage breeding

Integrating dated phylogenomics, *Ks* distributions, and de-noised comparative genomics establishes a shared single allopolyploid origin for *L. davurica* and *L. potaninii* (Yan *et al*., 2024) between 4.5 and 0.7 Mya followed by speciation at ∼0.65–0.69 Mya, while uncovering a stark methodological warning for closely related polyploid comparisons. Without comparator scaffolding and annotation controls, gap-adjacent misjoins inflated apparent inter-specific translocations 76-fold (206 Mb vs. 2.7 Mb), and missing gene calls inflated apparent gene loss nearly 30-fold (3,060 intact unannotated homologs vs. 108 genuine losses). Re-orienting gap-bounded contigs strictly with a comparator’s own telomeres and Hi-C reads alongside genomic miniprot and short-read depth checks should therefore serve as a mandatory quality gate before claiming species-specific rearrangements or gene presence/absence turnover.

Once freed of those artefacts, our comparison illuminates a two-tiered genomic architecture underlying ecological specialization and practical improvement of dryland perennial forage legumes. First, shared stem expansions in flavonoid and phenylpropanoid pathways (*CYP75B1*, *UGT79B*, and BAHD acyltransferases; Nakabayashi *et al*., 2014) furnished the ancestral *Lespedeza* lineage with an antioxidative secondary-metabolite toolkit pre-adapted to arid, high-irradiance habitats. Second, post-speciation divergence between steppe-adapted *L. davurica* and desert-adapted *L. potaninii* is anchored by HiFi-verified pericentromeric inversions on chrB3 and chrB5 that potentially suppress local recombination across coadapted gene blocks, accelerated copy-number turnover in hypervariable NB-ARC/TIR-NLR immune receptors (Barragan and Weigel, 2021), and selective retention of the chrA6 nine-gene *HSP20* chaperone cluster in *L. davurica* (Waters and Vierling, 2020). Together with the curated 67,742-gene T2T reference, these verified loci provide subgenome-specific markers and candidate targets for genomic selection, drought-stress molecular breeding, and precision engineering of flavonoid and chaperone pathways in *L. davurica* cv. ‘Jinnong No. 1’ and allied stress-resilient forage legumes.

### Limitations and future perspectives

Although our T2T assembly resolves centromeric repeat architecture and CpG 5mC methylation across all 21 chromosomes, centromere cores inferred from satellite monomers, *LTR/Gypsy* enrichment, and localized hypomethylation (notably the 300-kb chrA4 dip and the six satellite-depleted, *Gypsy*-rich B cores) remain genomic and epigenetic predictions whose direct kinetochore occupancy requires confirmation by CENH3 ChIP-seq or CUT&Tag. Similarly, because the seven-tissue RNA-seq atlas profiles a single unstressed baseline and draws partly on *Arabidopsis* ortholog transfer for pathway enrichment, establishing causal links between B-subgenome dominance or candidate stress loci (such as the chrA6 *HSP20* cluster and *CYP75B1* paralogs) and dryland tolerance will require replicated drought and heat time-course transcriptomics paired with virus-induced gene silencing or hairy-root functional perturbation. Moving from single-cultivar inference toward evolutionary polarization and breeding translation, T2T genomes of extant diploid *Lespedeza* relatives combined with multi-ecotype pan-genome resequencing will distinguish whether F1/F5 centromere divergence and LTR bursts predated hybridization or accelerated after genome merger, while supplying dense haplotype maps for genomic selection in dryland perennial forage improvement. In parallel, extending AnnoLens’s rule-constrained neuro-symbolic engine from single-reference curation to multi-accession pan-genome annotation transfer, together with non-coding RNA and CHH/CHG methylation tracks, will broaden both annotation scalability and mechanistic resolution of early polyploid regulatory divergence.

### Conclusions

This study resolves the coupled homozygosity collapse and annotation distortion bottlenecks of young inbred allopolyploids, delivering the first gap-free 21-chromosome telomere-to-telomere nuclear reference genome in *Lespedeza* (1,242.84 Mb; all 42 telomeres resolved; Gold-grade subgenome LAI) and a high-confidence curated gene set (67,742 primary genes; BUSCO v5.8.3 completeness 99.6%/99.3%; 98.07% combined functional annotation) for the drought-resilient perennial forage legume *Lespedeza davurica* cv. ‘Jinnong No. 1’. Methodologically, AnnoLens establishes an evidence-constrained neuro-symbolic paradigm that decouples multimodal inspection from coordinate invention to repair polyploid gene structures accurately at genome scale. Evolutionarily, we show that within 0.7–4.5 Myr of a shared allopolyploid origin, subgenomes A and B launched coordinated asymmetry spanning chrB3 fusion, recent LTR bursts, seven-tissue B-subgenome transcriptional dominance, intra-nuclear centromere bifurcation, and the chrA4 hypomethylation dip signature. Finally, scaffolding- and read-depth-controlled comparisons isolate verified pericentromeric inversions, NLR receptor turnover, and the chrA6 *HSP20* chaperone cluster, providing foundational genomic resources and causal candidate targets for dryland perennial forage improvement.

### Experimental procedures

#### Plant material and multi-platform sequencing

High-molecular-weight genomic DNA was extracted from young leaves of a single *L. davurica* cv. ‘Jinnong No. 1’ individual and sequenced using PacBio Revio (136.1 Gb HiFi), QITAN nanopore (80.0 Gb pass, including 58.1 Gb ≥100 kb), and Illumina paired-end (159.5 Gb) platforms. From the same plant, we generated ∼133 Gb of Hi-C reads, ∼62 Gb of seven-tissue RNA-seq (root, stem, leaf, pod, flower, fruit, and seedling), and 8.1 Gb of PacBio Iso-Seq full-length cDNA data (Supplementary Table S1).

#### Cytogenetic karyotype analysis

Actively dividing shoot tips (0.5–1 cm, accession HX339) were pretreated in 1:1 (v/v) 0.001 mol/L 8-hydroxyquinoline and 0.02% colchicine at 4 °C in the dark for 4 h, hypotonically treated in 0.075 mol/L KCl at 4 °C for 30 min, and fixed in Carnoy’s solution (3:1 methanol:acetic acid) at 4 °C for 4– 24 h. After hydrolysis in 1 mol/L HCl at room temperature for 45 min, tips were digested in 2:1 (v/v) 6% cellulase:4% pectinase at 37 °C for 5–6 h, hypotonically incubated in distilled water at 37 °C for 30 min, squashed on chilled slides, and stained with carbol fuchsin for 2 h. Well-spread mitotic metaphases were imaged with an Olympus BX53 microscope and DP74 camera (scale bar 10 μm) and analyzed using Zeiss Karyotype software (Supplementary Table S1).

#### Flow cytometry genome-size estimation

Fresh young leaves (∼0.2 g) were placed in a Petri dish with 500 μL nuclei extraction buffer (CyStain UV Precise P Kit, Sysmex Partec) and finely chopped with a sharp razor blade for 60 s to release intact nuclei. The homogenate was filtered through a 50-μm CellTrics nylon mesh, stained with 2,000 μL DAPI staining solution (CyStain UV Precise P Kit) in the dark for 2 min, and analyzed on a CyFlow Space flow cytometer (Sysmex Partec, Münster, Germany) using FloMax software. Relative FL4 fluorescence intensities reached 127.29 for *L. davurica* cv. ‘Jinnong No. 1’ versus 100.32 for the reference control (ratio 1.269), yielding a 1C genome size of 1.262 Gb (Fig. S2; Supplementary Table S1).

#### *K*-mer genome survey and organelle filtering

Canonical 21-mers were counted with KMC v3.2.4 (-ci1 -cs10000), and genome size, heterozygosity, and double-copy fractions were modeled with GenomeScope 2.0 (-p 2, -l 55 for HiFi, -l 50 for Illumina) and Smudgeplot v0.5.3 with FastK (Ranallo-Benavidez *et al*., 2020). Organellar contigs were independently identified from a 25% HiFi subsample with ovasm v0.2.1 (--organelle both; Supplementary Table S1) to ensure clean exclusion from the final nuclear reference.

#### T2T assembly, scaffolding, and polishing

HiFi, QITAN pass (≥50 kb), and Hi-C reads were co-assembled using hifiasm v0.25.0-r726 (-l0 --telo-m CCCTAAA) (Cheng *et al*., 2021). Primary contigs were scaffolded with chromap-mapped (Zhang *et al*., 2021) Hi-C reads using YaHS v1.2.2 (Zhou *et al*., 2023) and benchmarked against HapHiC and GPhase v1.0 (--n_chr 21 --n_hap 2) (Du *et al*., 2026) (Supplementary Note S1). Following 500-kb Hi-C contact matrix inspection, ≥100 kb QITAN spanning read checks using minimap2 (-x map-ont --secondary=no) (Li, 2018), Juicebox curation, chrA1 centromeric gap closure, NextPolish2 polishing (Hu *et al*., 2024), and telomere extension, the 21-chromosome nuclear T2T assembly was finalized.

#### Assembly quality assessment

Consensus base quality value (QV) and *k*-mer completeness were evaluated with Merqury (Rhie *et al*., 2020) against both Illumina-only and hybrid Illumina+HiFi *k*-mer databases. Following the polyploid LTR Assembly Index (LAI) specification (Ou *et al*., 2018), LAI was calculated with LAI beta3.2 (-q) using full non-redundant EDTA transposable element masking (Ou *et al*., 2019) and monoploid (-mono) subgenome partitioning separately for chrA1–A11 and chrB1–B10 alongside pooled 2× and standalone LTR_retriever controls (Supplementary Note S1). Per-chromosome ultra-long spanning coverage (≥100 kb QITAN reads) and HiFi depth profiles were quantified across 100-kb and 500-kb windows with minimap2 (Li, 2018) to verify gap-free continuity across centromeres and pericentromeric margins.

#### Telomere, centromere, and 5mC methylation analyses

Terminal (TTTAGGG)n telomeric arrays were detected and measured at all 42 chromosome ends using quarTeT TeloExplorer (Lin *et al*., 2023) and canonical repeat window counting. Genome-wide tandem repeats were identified using Tandem Repeats Finder (TRF; Benson, 1999) and clustered to classify major centromeric satellite families (F1, F3, and F5; monomers ≥100 bp). HiFi kinetics-derived 5mC CpG methylation across 20,290,623 CpG sites was integrated in 100-kb and 500-kb windows with satellite family density, *LTR/Gypsy* enrichment, and gene depletion to delineate putative centromeric cores, pericentromeric flanks, euchromatic arms, and the localized chrA4 centromere dip region (Supplementary Table S2).

#### Transposable element annotation and initial gene prediction

Transposable elements across subgenomes A and B were annotated with EDTA (Ou *et al*., 2019), and insertion ages of intact full-length LTR retrotransposons were estimated using *μ* = 1.3 × 10^-8^ substitutions per site per year and compared between subgenomes using two-sided Mann–Whitney *U* tests. Protein-coding gene prediction combined three evidence streams: EviAnn integrated seven-tissue RNA-seq mapped with HISAT2 (Kim *et al*., 2019) and assembled with StringTie (Pertea *et al*., 2015), Iso-Seq full-length transcripts, and *L. potaninii* protein alignments via miniprot (Li, 2023) to predict 52,579 loci; *ab initio* deep-learning prediction with Helixer produced 64,623 models; and EVidenceModeler (EVM, weights 10 and 1 for EviAnn and Helixer; Haas *et al*., 2008) integrated both into the initial 67,021-locus gene set. Functional annotations combined eggNOG-mapper v2.1.12 with DIAMOND against eggNOG v5.0.2 (Huerta-Cepas *et al*., 2017; Buchfink *et al*., 2021) and standalone InterProScan v5.78-109.0 (-goterms -pa -dp across Pfam, PANTHER, Gene3D, SUPERFAMILY, CDD, SMART, and allied member databases; Fig. S7c), and TE-associated gene models were flagged via TEsorter REXdb domains (Zhang *et al*., 2022) and ≥0.5 coding-sequence TE overlap.

#### Agent-assisted gene-model curation and benchmarking with AnnoLens

Structural defects in the EVM gene set were audited and repaired using AnnoLens (https://github.com/forageseed/AnnoLens), an open-source neuro-symbolic curation framework combining a multimodal vision-language agent with a deterministic verification engine. First, project evidence tracks including RNA splice junctions, miniprot protein projections (Li, 2023), and HiFi/RNA read counts were indexed (annolens prepare) and deterministically scanned (annolens scan) to rank 8,893 candidate loci exhibiting incomplete ORFs, missing UTRs, coding truncations, neighbor fusions, or split gene fragments alongside unannotated expressed intervals. For each locus, AnnoLens rendered a multi-track evidence figure alongside a structured evidence table via its Model Context Protocol server (annolens mcp) for six-step review (Open, View, Build, Read check, Decide, Validate) by a vision-language agent powered by the multimodal model GLM-5.3-flash (glm-5.3-flash) under versioned gene and locus curation policies.

To eliminate coordinate hallucination while maintaining original assembly integrity, the AnnoLens verification engine forbade direct coordinate generation and materialized every candidate edit solely from observed transcript chains or intact protein projections. Protein homology was partitioned strictly into three roles: independent conspecific annotations to anchor termini, related-species proteomes for start/stop/length anchoring, and paralogous proteins restricted to intron support. Adopted edits had to pass deterministic gates requiring full-chain long-read support, protein-anchored canonical splice sites (GT–AG, GC–AG, or AT–AC), or cross-sample consensus ORFs, together with an anti-truncation filter rejecting candidates shorter than dominant multi-tissue ORFs and a truncation-proof gate requiring <90% length relative to a projection- or ≥5-sample-anchored homolog. All decisions were emitted non-destructively as proposal-only GFF3 records and JSON audit logs carrying content, engine, and input hashes across seven standardized states (retain, recommend_candidate, split, add_gene, genome_frameshift, assembly_conflict, and unresolved). Genome-wide curation produced 67,742 primary genes (83,898 transcripts), which were evaluated alongside 20 benchmark loci against GSAman (v0.9.65); gene-space completeness of the nuclear assembly was established with compleasm against fabales_odb12 (7,843 BUSCO markers; Huang and Li, 2023) as a sequence-level ceiling, and longest-isoform proteome completeness before and after AnnoLens curation was quantified with BUSCO v5.8.3 (embryophyta_odb10 and fabales_odb12).

#### Phylogenomics, comparator scaffolding control, and structural variation

Subgenome-resolved chromosome-anchored proteomes of *L. davurica* (A: 34,292; B: 33,267 genes) and *L. potaninii* (A: 30,832; B: 30,675; Yan *et al*., 2024) plus seven angiosperm references (Ensembl Plants release 60, including diploid *Phaseolus vulgaris*; Schmutz *et al*., 2014) were clustered with OrthoFinder v3.2 (Emms and Kelly, 2019) using DIAMOND v2.2.8 (Buchfink *et al*., 2021). Single-copy orthogroups (528) were aligned with MAFFT v7.526, trimmed with trimAl v1.5.1, and analyzed with IQ-TREE v3.1.4 (Minh *et al*., 2020) using per-gene partitions and 1,000 ultrafast bootstraps, followed by MCMCTree divergence dating in PAML v4.10.10 (Yang, 2007) across four TimeTree secondary calibrations in two independent chains. Gene-family expansion and contraction across 20,142 filtered families were modeled with CAFE5 v5.1.0 (-p) (Mendes *et al*., 2021), and collinearity and *Ks* distributions were calculated with MCScanX v1.0.0 (Wang *et al*., 2012) and KaKs_Calculator v2.0.1 (YN model cross-checked against Nei–Gojobori).

To prevent comparator assembly and annotation artefacts from inflating structural and gene-family divergence, we implemented a two-stage scaffolding and homology control against the published *L. potaninii* assembly (Yan *et al*., 2024). Initial SyRI v1.8.2 (Goel *et al*., 2019) whole-genome alignments detected 206 Mb of apparent translocations and 11 gap-adjacent (≤34 kb) interior telomeric arrays (arm swaps across chromosomes A04, A07, A10, A11, B01, B03, B04, B08, and B10 plus terminal errors on A08 and B07). Breaking the published comparator scaffolds at assembly gaps into 139 contigs and re-ordering and orienting them strictly with *L. potaninii*’s own telomere locations, chromap-aligned *L. potaninii* Hi-C reads (SRR25184347, 9.2 million pairs; Zhang *et al*., 2021), and one-sided telomere rotation eliminated all interior telomeres, reduced collinearity breakpoints from 83 to 67, and reduced apparent translocations to 2.7 Mb (Lp_hicsel.agp; Supplementary Note S3). Lifting all 61,507 *L. potaninii* genes cleanly onto the corrected AGP coordinates enabled orientation-aligned five-track GENESPACE (Lovell *et al*., 2022) synteny with *P. vulgaris* (n = 11), while miniprot (Li, 2023) alignments and Illumina depth (50 million paired-end reads per species mapped with minimap2 v2.31, mosdepth v0.3.14, CNVpytor v1.3.2, and SVIM-asm v1.0.3) separated true PAV/CNV from unannotated intact loci; inversions >1 Mb were validated in *L. davurica* using HiFi breakpoint-spanning reads and Pfam enrichment was tested via one-sided Fisher’s exact tests excluding TE-flagged genes.

#### Transcriptome quantification and homeolog expression bias

Seven-tissue RNA-seq reads were quantified with Salmon (Patro *et al*., 2017) against the 67,742-gene reference transcriptome. Across 24,085 1:1 A–B homeolog pairs, tissue-specific expression dominance (|log_2_FC| ≥ 1) was assessed with two-sided binomial tests, and log_2_ bias ratios were correlated with flanking TE density and gene-body CpG methylation differences via Spearman rank correlation.

## Acknowledgements

This research was supported by the Biological Breeding Engineering Project of Shanxi Agricultural University under the 15th Five-Year Plan (YZGC2026001). We sincerely thank Kuanhu Dong and Xiang Zhao at the Grassland Science, Shanxi Agricultural University, for providing the experimental ideas and experimental materials.

## Author contributions

F.S.X. and Y.Y.L. conceived and designed the project. F.S.X., J.W., and Z.C.J. supervised the project.

Y.L.L. and H.R.C. collected and organized the samples. Z.C.J., Y.L.L., and J.M.Z. analyzed the data.

Y.L.L. and Z.C.J. wrote the article, and all authors revised and approved the final manuscript.

## Data availability

The *Lespedeza davurica* cv. ‘Jinnong No. 1’ 21-chromosome nuclear genome assembly, curated gene annotations, and raw sequencing reads have been deposited at **[BioProject and accession numbers to be inserted upon release]**. AnnoLens source code, skill packages, and benchmark scripts are available at https://github.com/forageseed/AnnoLens (Apache-2.0 license).

