## Supplementary Figures and Tables for "A telomere-to-telomere genome assembly and agent-curated annotation of allotetraploid *Lespedeza davurica* illuminate rapid subgenome asymmetry and adaptive genome architecture"

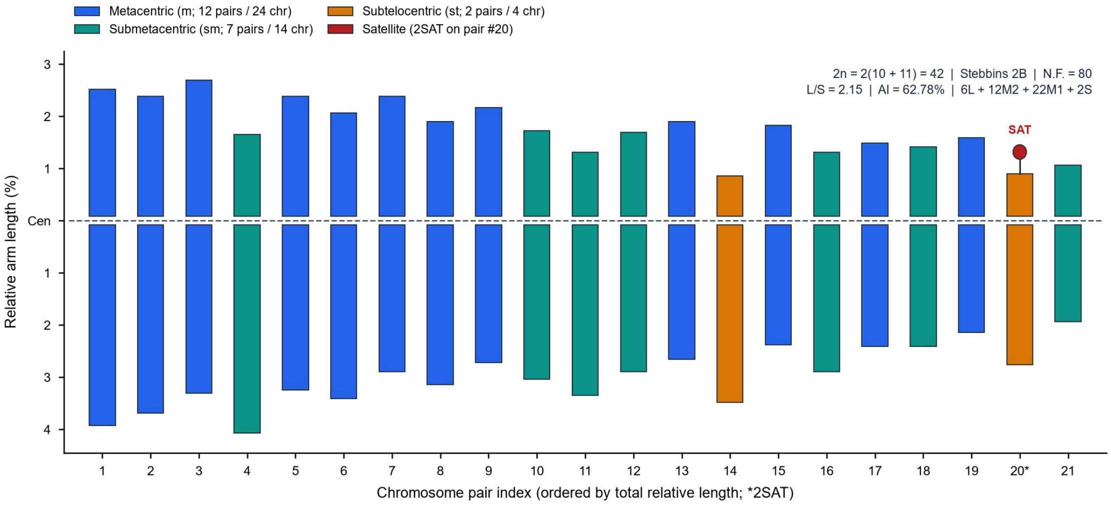


**Figure S1.** Cytogenetic idiogram of the 21 chromosome pairs of *L. davurica* (HX339; $2n = 2(10 + 11) = 42 = 24m + 14sm + 4st[2SAT]$, Stebbins type 2B), ordered by total relative length and highlighting satellited pair #20 (2SAT).

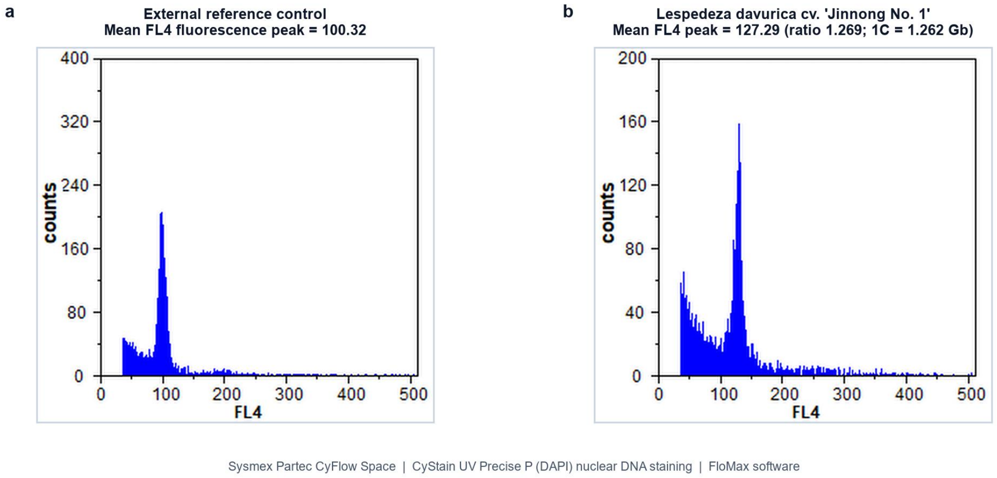


**Figure S2.** Flow cytometry nuclear DNA content analysis of *L. davurica* cv. 'Jinnong No. 1' (CyFlow Space, CyStain UV Precise P / DAPI, FloMax): **(a)** external reference control (FL4 mean = 100.32) and **(b)** *L. davurica* cv. 'Jinnong No. 1' (FL4 mean = 127.29, fluorescence ratio 1.269, corresponding to 1C = 1.262 Gb).

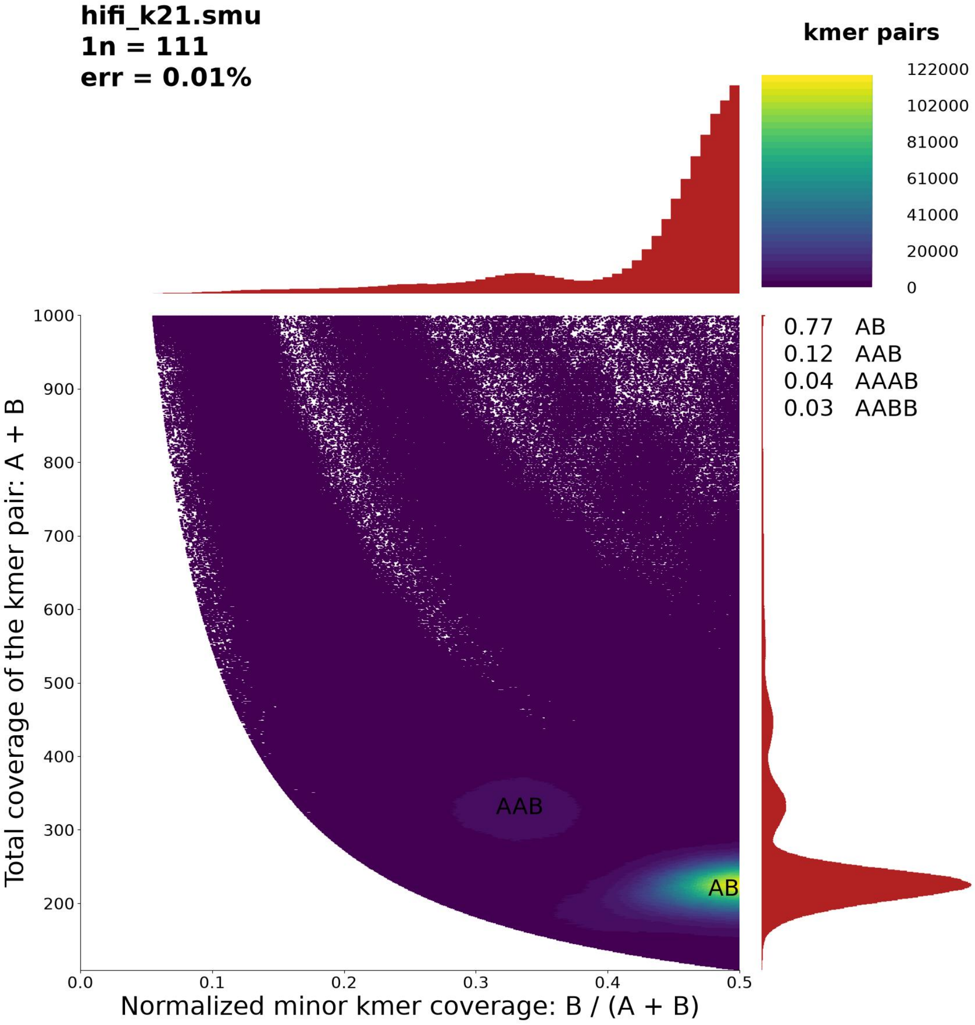


**Figure S3.** Smudgeplot (k = 21) topology of HiFi *k*-mers corroborating allotetraploid AABB structure in *L. davurica* cv. 'Jinnong No. 1'.

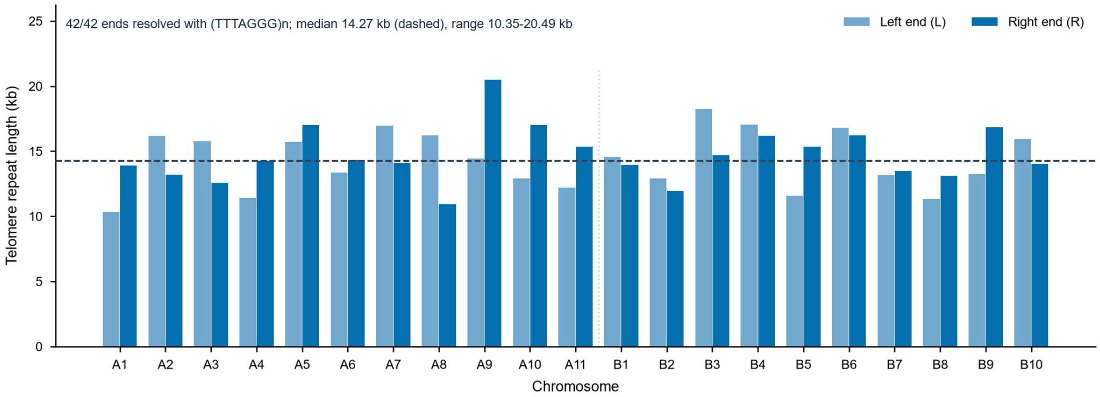


**Figure S4.** Terminal (TTTAGGG)n telomere repeat array lengths across all 42 chromosome ends in the 21-chromosome nuclear assembly (median 14.27 kb, range 10.35–20.49 kb).

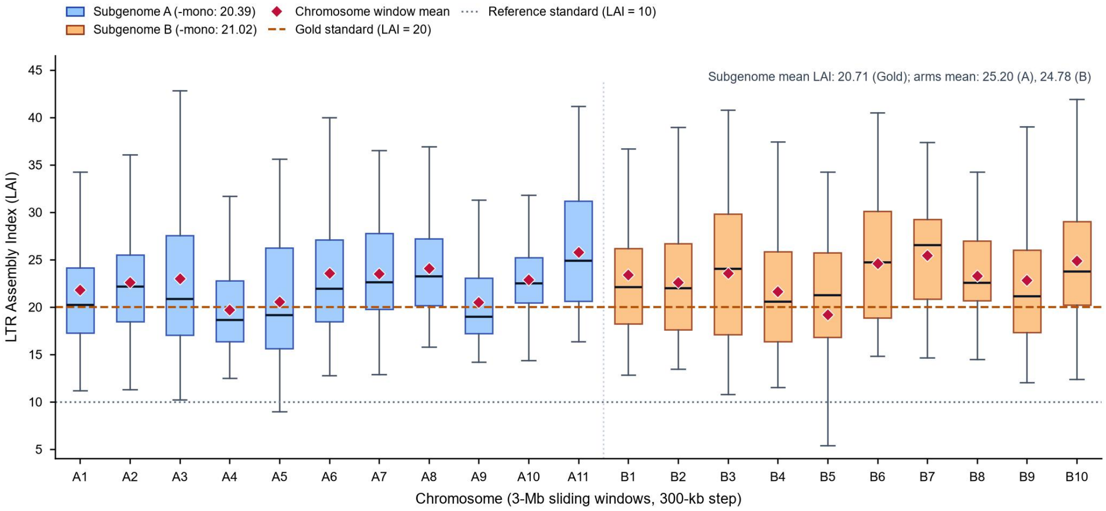


**Figure S5.** Per-chromosome 3-Mb sliding-window LTR Assembly Index (LAI) distributions evaluated with EDTA TE masking and -mono subgenome partitioning (Subgenome A = 20.39, Subgenome B = 21.02, subgenome mean 20.71, Gold threshold LAI = 20).

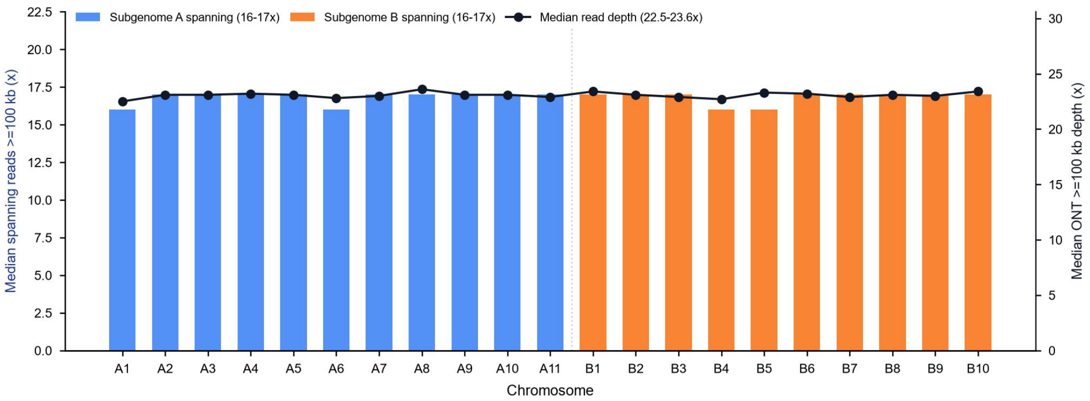


**Figure S6.** Chromosome-wide QITAN ≥100 kb ultra-long read median spanning coverage (16–17×) and read depth (22.5–23.6×) across the 21 nuclear chromosomes.

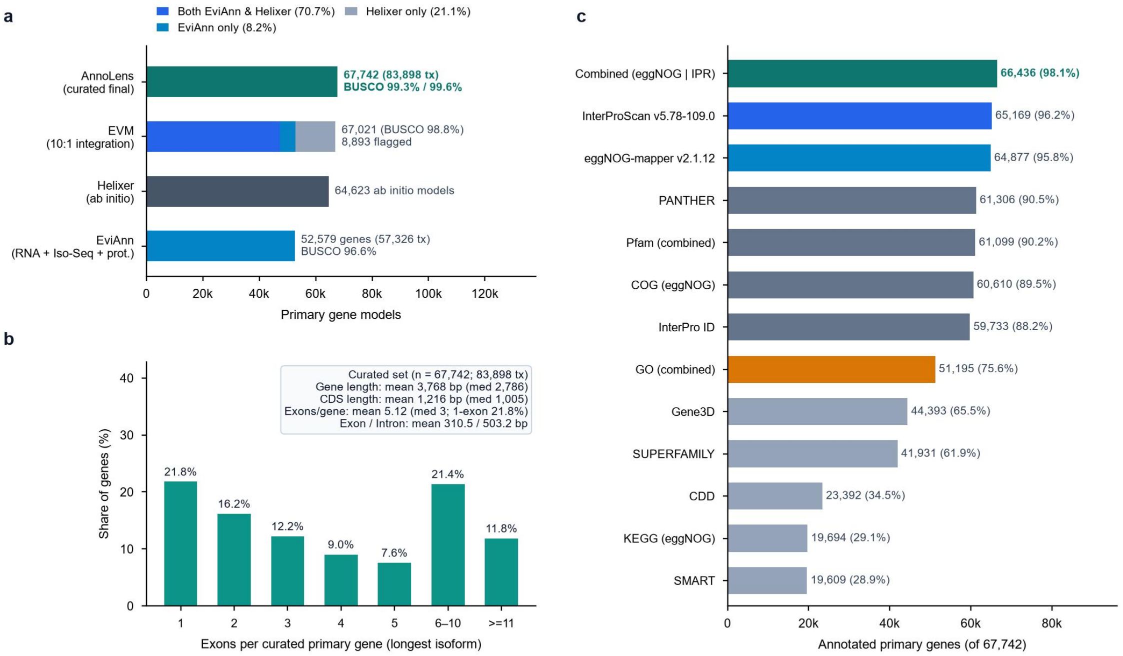


**Figure S7.** Multi-evidence gene prediction integration (EviAnn RNA + Iso-Seq + protein, Helixer *ab initio*, EVM 10:1 integration, and AnnoLens curated final), exon count and gene-structure metrics across 67,742 curated primary genes, and combined InterProScan v5.78-109.0 plus eggNOG-mapper v2.1.12 functional annotation coverage.

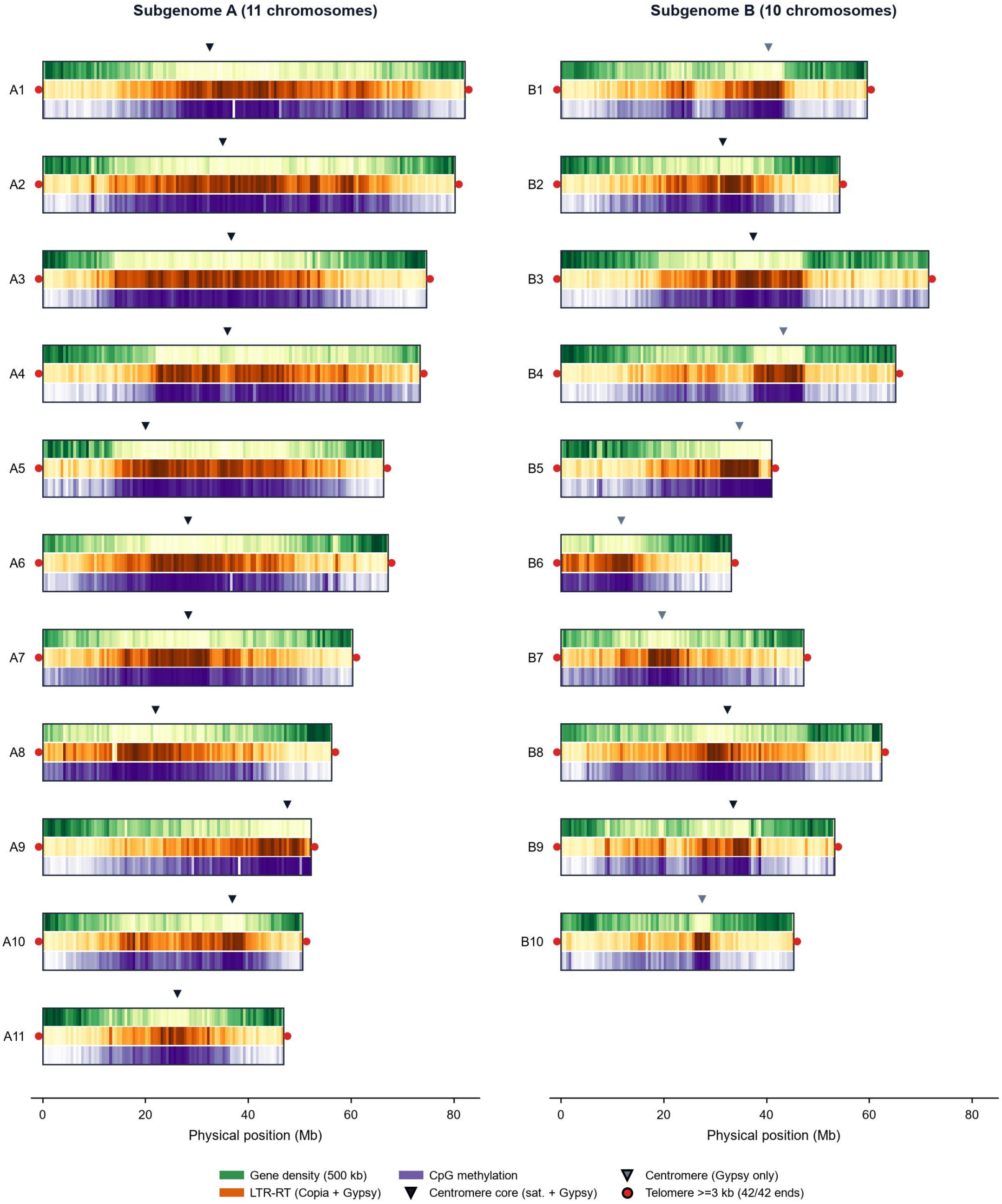


**Figure S8.** Genome-wide 500-kb landscape of gene density, LTR retrotransposons (Copia + Gypsy), CpG methylation, centromeric cores, and 42 terminal telomeres across the 21 chromosomes.

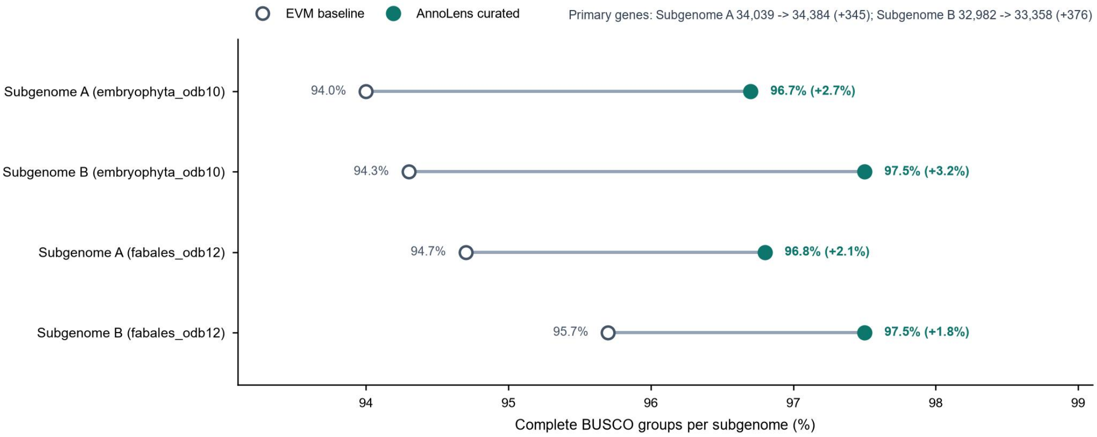


**Figure S9.** Subgenome-resolved AnnoLens curation metrics showing proteome BUSCO v5.8.3 completeness gains (embryophyta_odb10 and fabales_odb12) and primary gene additions across subgenomes A and B.

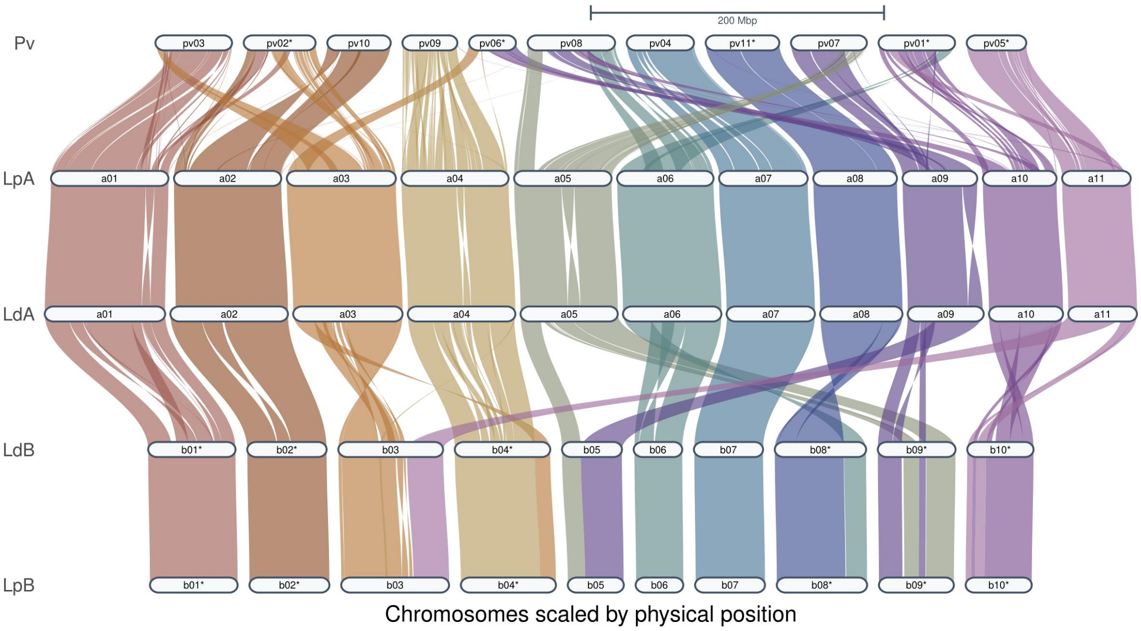


**Figure S10.** Corrected 5-track GENESPACE riparian synteny alignment across scaffold- and orientation-fixed *L. potaninii* (LpB, LpA), *L. davurica* (LdB, LdA), and the diploid outgroup *Phaseolus vulgaris* (Pv, $n = 11$), confirming end-to-end chromosome collinearity and polarizing the chrB3 fusion of ancestral chrA3 and chrA11.

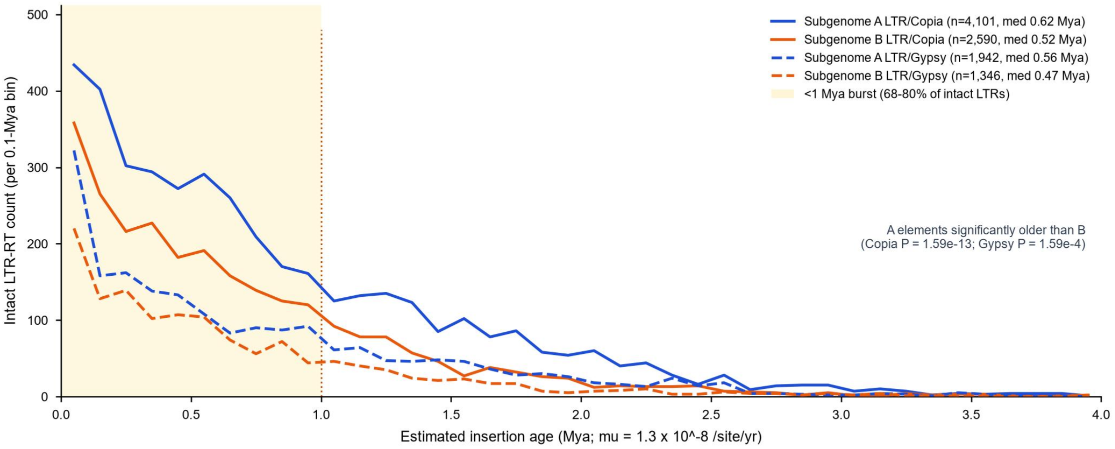


**Figure S11.** Insertion age profiles of intact *LTR/Copia* and *LTR/Gypsy* retrotransposons across subgenomes A and B ($\mu = 1.3 \times 10^{-8}$), illustrating the <1 Mya burst and older median age in subgenome A.

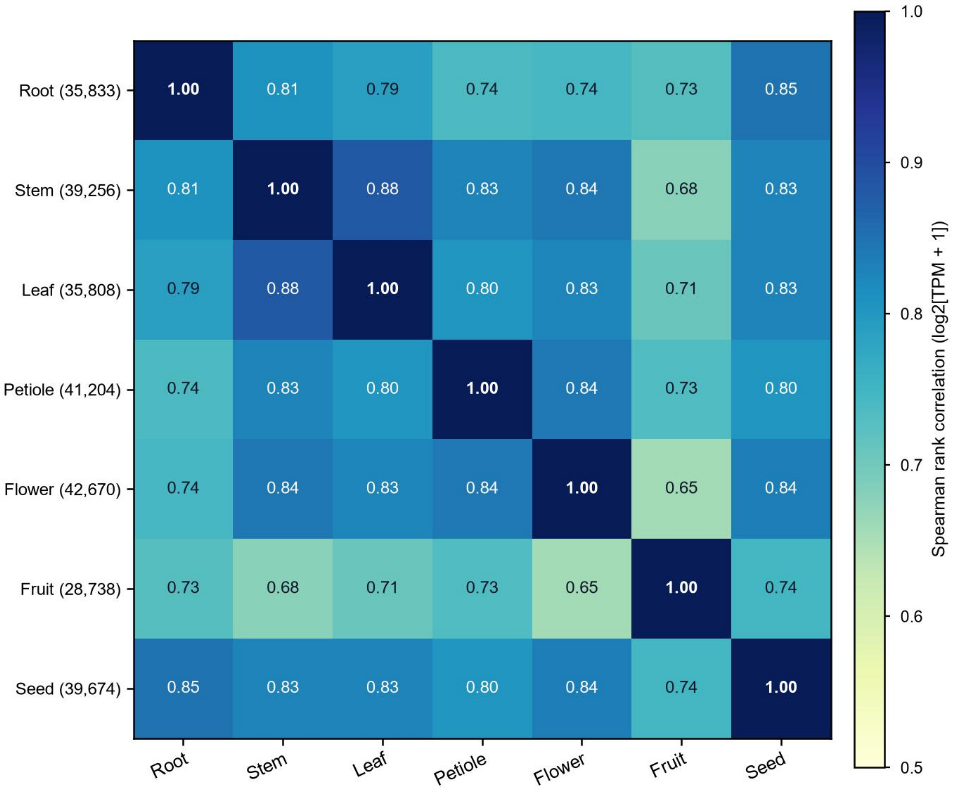


**Figure S12.** Pairwise Spearman correlation (log2[TPM + 1]) and expressed gene counts (TPM $\geq$ 1) across the seven *L. davurica* RNA-seq tissue libraries (Root, Stem, Leaf, Petiole, Flower, Fruit, and Seed).

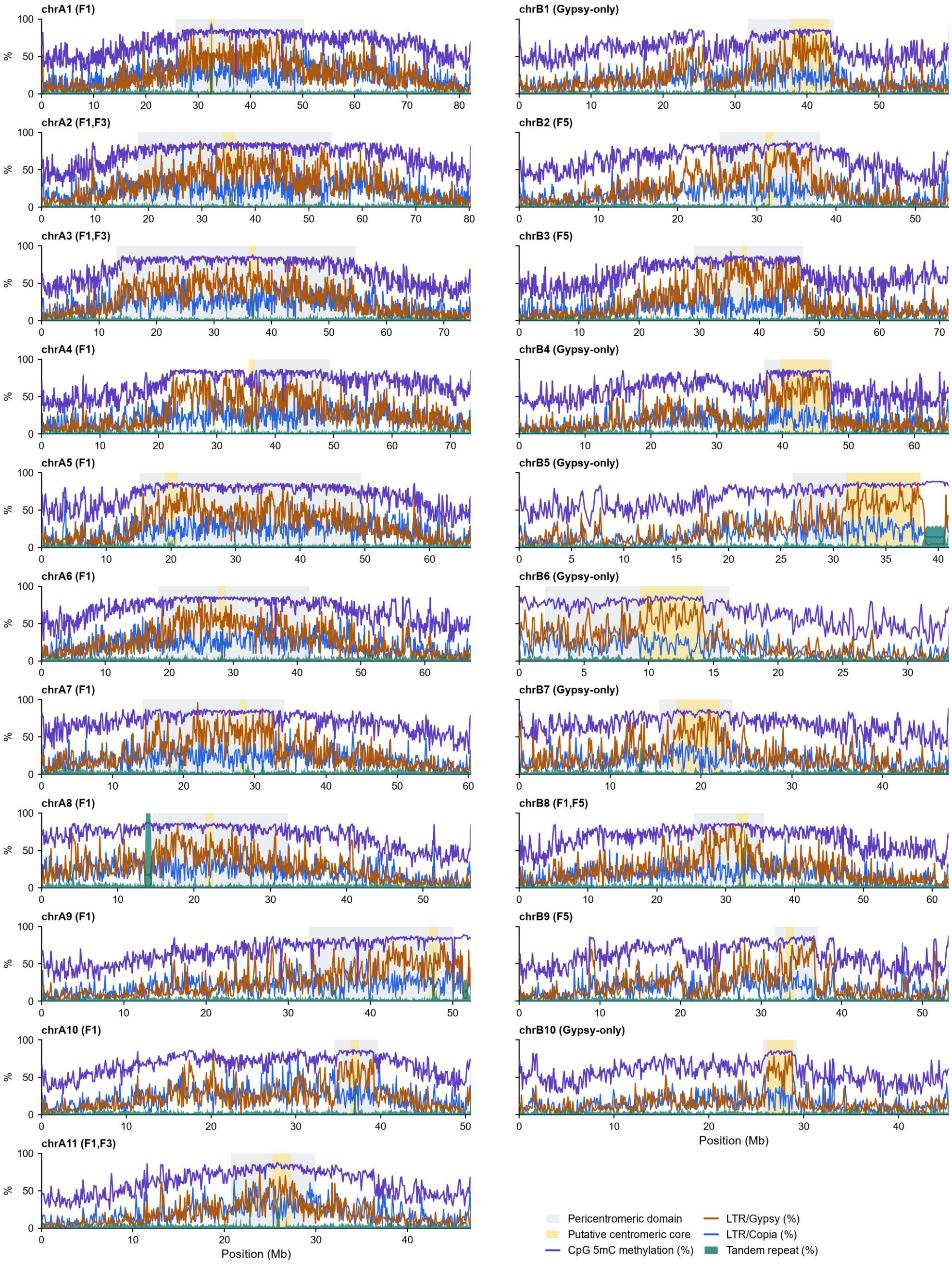


**Figure S13.** Whole-genome 21-chromosome centromere localization profiles integrating HiFi CpG 5mC methylation, *LTR/Gypsy*, *LTR/Copia*, and tandem repeat density across 100-kb windows.

### Supplementary Tables

#### Table S1. Multi-platform sequencing datasets generated for *L. davurica* cv. 'Jinnong No. 1'

| Data type | Platform / Source | Bases / Reads | Read N50 / Quality | Approx. depth (1C = 1.262 Gb) |
| --- | --- | --- | --- | --- |
| PacBio HiFi | PacBio Revio | 136.1 Gb (6.46 M reads) | N50 21.2 kb, Q33 | ~108× |

| Data type | Platform / Source | Bases / Reads | Read N50 / Quality | Approx. depth (1C = 1.262 Gb) |
| --- | --- | --- | --- | --- |
| Ultra-long ONT (pass all) | QITAN | 80.0 Gb (4.10 M reads) | N50 72 kb, mean Q17.7, max 1.05 Mb | ~63× |
| Ultra-long ONT (≥100 kb pass) | QITAN subset | 58.1 Gb | ≥100 kb | ~46× |
| Illumina WGS | Illumina PE | 159.5 Gb | Q30 98.9%, GC 35.5% | ~126× |
| Hi-C (same individual) | DNBSEQ / Hi-C | ~133 Gb (443,209,363 pairs) | 338,574,190 filtered reads | ~105× |
| RNA-seq (7 tissues: R, St, L, P, Fl, Fr, Se) | Illumina PE | ~62 Gb | Mapping rate 90.55–95.74% | — |
| Iso-Seq (full-length cDNA) | PacBio Iso-Seq | 8.1 Gb | — | — |

#### Table S2. Assembly stages, organelle genomes, and nuclear genome quality benchmarks

| Stage / Benchmark | Scope | Key Metric / Result | Details |
| --- | --- | --- | --- |
| Flow cytometry (CyFlow Space) | 1C genome size | 1.262 Gb (1,262.15 Mb) | CyStain UV Precise P / DAPI; FL4 peak 127.29 vs. control 100.32 (ratio 1.269) |
| Primary assembly (hifiasm) | 236 contigs | 1,263.4 Mb; contig N50 = 59.6 Mb | 13 T2T contigs (22 ≥10 Mb = 1,239.8 Mb); longest 80.2 Mb |
| Nuclear pseudochromosomes | 21 chr | 1,242,843,246 bp; scaffold N50 = 62.36 Mb | GC 34.05%; 42/42 telomeres (+78 unplaced = 10.10 Mb) |
| Organelles (ovasm v0.2.1) | cpDNA / mtDNA | 149,075 bp / 378,667 bp linear path | Chloroplast IR 23,267 bp; mtDNA graph 409,331 bp |
| Merqury QV | Nuclear T2T | Illumina 50.14 (98.85%) / Hybrid 73.10 (99.35%) | Consensus accuracy & *k*-mer completeness |
| compleasm (fabales_odb12) | Nuclear T2T | 99.60% (7,812 / 7,843) | S: 2.09% (164), D: 97.51% (7,648), F: 0.03% (2), M: 0.37% (29) |
| LAI (EDTA + -mono) | SubA / SubB | **20.39** (arms 25.20) / **21.02** (arms 24.78) | Mean **20.71 (Gold)**; pooled 2× EDTA 19.41; standalone LTR_retriever 17.99 |

#### Table S3. Cytogenetic mitotic karyotype morphometrics of *L. davurica* (HX339; 2n = 2(10 + 11) = 42)

*Karyotype formula: 2n = 2(10 + 11) = 42 = 24m + 14sm + 4st(2SAT); Stebbins type 2B; N.F. = 80; longest/shortest ratio (L/S) = 2.15; arm ratio >2 proportion = 0.24; asymmetry index (AI) = 62.78%; relative length constitution = 6L + 12M2 + 22M1 + 2S.*

| Pair | Short arm (%) | Long arm (%) | Total RL (%) | Index of RL | Centromere index (%) | Arm ratio (L/S) | Type |
| --- | --- | --- | --- | --- | --- | --- | --- |
| 1 | 2.518 | 3.932 | 6.450 | 1.354 | 39.039 | 1.562 | m |
| 2 | 2.380 | 3.691 | 6.071 | 1.275 | 39.203 | 1.551 | m |
| 3 | 2.691 | 3.311 | 6.002 | 1.260 | 44.835 | 1.230 | m |
| 4 | 1.656 | 4.070 | 5.726 | 1.202 | 28.921 | 2.458 | sm |
| 5 | 2.380 | 3.242 | 5.622 | 1.181 | 42.334 | 1.362 | m |
| 6 | 2.070 | 3.415 | 5.485 | 1.152 | 37.739 | 1.650 | m |
| 7 | 2.380 | 2.898 | 5.278 | 1.108 | 45.093 | 1.218 | m |

| Pair | Short arm (%) | Long arm (%) | Total RL (%) | Index of RL | Centromere index (%) | Arm ratio (L/S) | Type |
|---|---|---|---|---|---|---|---|
| 8 | 1.897 | 3.139 | 5.036 | 1.058 | 37.669 | 1.655 | m |
| 9 | 2.173 | 2.725 | 4.898 | 1.029 | 44.365 | 1.254 | m |
| 10 | 1.725 | 3.036 | 4.761 | 1.000 | 36.232 | 1.760 | sm |
| 11 | 1.311 | 3.346 | 4.657 | 0.978 | 28.151 | 2.552 | sm |
| 12 | 1.690 | 2.898 | 4.588 | 0.963 | 36.835 | 1.715 | sm |
| 13 | 1.897 | 2.656 | 4.553 | 0.956 | 41.665 | 1.400 | m |
| 14 | 0.862 | 3.484 | 4.346 | 0.913 | 19.834 | 4.042 | st |
| 15 | 1.828 | 2.380 | 4.208 | 0.884 | 43.441 | 1.302 | m |
| 16 | 1.311 | 2.898 | 4.209 | 0.884 | 31.148 | 2.211 | sm |
| 17 | 1.483 | 2.415 | 3.898 | 0.819 | 38.045 | 1.628 | m |
| 18 | 1.414 | 2.415 | 3.829 | 0.804 | 36.929 | 1.708 | sm |
| 19 | 1.587 | 2.139 | 3.726 | 0.782 | 42.593 | 1.348 | m |
| 20* | 0.897 | 2.760 | 3.657 | 0.768 | 24.528 | 3.077 | st (2SAT) |
| 21 | 1.069 | 1.932 | 3.001 | 0.630 | 35.621 | 1.807 | sm |

**Satellite length excluded from chromosome length measurement.*

#### Table S4. Master 21-chromosome table: assembly, genes, telomeres, LAI, centromeres, and 5mC methylation

*(Metrics reflect the 21-chromosome nuclear assembly spanning 1,242,843,246 bp; per-chr LAI computed via EDTA + -mono.)*

| Chr | Length (bp) | Genes | Tel L / R (bp) | LAI mean (med) | Cen core (Mb) | Sat (kb, fam.) | 5mC core / peri / arm (%) | Confidence / note |
|---|---|---|---|---|---|---|---|---|
| chrA1 | 82,173,492 | 3,796 | 10,347 / 13,885 | 21.81 (20.22) | 31.92–33.14 | 216 (F1) | 85.3 / 80.7 / 62.3 | Medium |
| chrA2 | 80,257,103 | 3,489 | 16,175 / 13,188 | 22.59 (22.13) | 33.94–36.20 | 70 (F1,F3) | 83.4 / 80.5 / 63.2 | Medium |
| chrA3 | 74,643,001 | 3,845 | 15,778 / 12,563 | 23.01 (20.87) | 36.14–37.30 | 51 (F1,F3) | 84.7 / 79.8 / 52.4 | Medium |
| chrA4 | 73,423,336 | 3,300 | 11,415 / 14,260 | 19.70 (18.62) | 35.47–36.49 | 16 (F1) | 69.6 / 79.8 / 66.2 | High (CDR 65.3%) |
| chrA5 | 66,342,840 | 2,988 | 15,724 / 17,017 | 20.56 (19.12) | 19.03–21.06 | 32 (F1) | 83.7 / 80.4 / 59.1 | Medium |
| chrA6 | 67,168,336 | 3,106 | 13,364 / 14,290 | 23.58 (21.90) | 27.74–28.86 | 36 (F1) | 84.2 / 81.0 / 63.7 | Medium |
| chrA7 | 60,321,097 | 2,806 | 16,951 / 14,105 | 23.49 (22.62) | 27.84–28.87 | 23 (F1) | 83.1 / 81.0 / 66.8 | Medium |
| chrA8 | 56,226,700 | 2,658 | 16,200 / 10,934 | 24.06 (23.21) | 21.49–22.50 | 17 (F1) | 84.1 / 80.8 / 66.1 | Medium |
| chrA9 | 52,187,056 | 2,670 | 14,421 / 20,489 | 20.48 (18.99) | 47.09–48.17 | 72 (F1) | 83.5 / 79.6 / 60.0 | Medium |
| chrA10 | 50,614,535 | 2,561 | 12,907 / 16,995 | 22.88 (22.48) | 36.40–37.45 | 53 (F1) | 84.5 / 81.4 / 67.1 | Medium |
| chrA11 | 46,902,139 | 3,165 | 12,197 / 15,348 | 25.75 (24.86) | 25.26–27.22 | 41 (F1,F3) | 82.9 / 78.8 / 57.3 | Medium |
| chrB1 | 59,609,854 | 3,697 | 14,544 / 13,929 | 23.38 (22.07) | 37.70–43.10 | 0 (*Gypsy*-only) | 83.4 / 76.5 / 57.5 | Low |
| chrB2 | 54,183,520 | 3,373 | 12,889 / 11,962 | 22.60 (21.95) | 31.00–32.03 | 23 (F5) | 82.6 / 79.4 / 60.0 | Medium |
| chrB3 | 71,481,332 | 4,649 | 18,237 / 14,686 | 23.57 (24.03) | 36.94–37.94 | 5 (F5) | 84.0 / 80.6 / 56.6 | Medium (A3+A11 fusion) |
| chrB4 | 65,155,152 | 4,363 | 17,023 / 16,191 | 21.61 (20.53) | 39.60–47.00 | 0 (*Gypsy*-only) | 82.3 / 76.9 / 56.9 | Low |
| chrB5 | 40,975,886 | 2,322 | 11,568 / 15,352 | 19.22 (21.21) | 31.20–38.30 | 0 (*Gypsy*-only) | 83.8 / 78.5 / 61.5 | Low |
| chrB6 | 33,138,458 | 1,940 | 16,811 / 16,211 | 24.57 (24.68) | 9.30–14.20 | 0 (*Gypsy*-only) | 83.1 / 76.5 / 53.8 | Low |
| chrB7 | 47,220,236 | 2,639 | 13,170 / 13,486 | 25.41 (26.50) | 17.30–22.10 | 0 (*Gypsy*-only) | 82.9 / 77.8 / 65.4 | Low |
| chrB8 | 62,358,056 | 3,596 | 11,318 / 13,117 | 23.27 (22.57) | 31.55–33.27 | 194 (F1,F5) | 83.6 / 81.0 / 64.8 | Medium |
| chrB9 | 53,227,055 | 3,330 | 13,239 / 16,855 | 22.85 (21.15) | 33.03–34.06 | 18 (F5) | 81.7 / 80.5 / 60.5 | Medium |
| chrB10 | 45,234,062 | 3,447 | 15,913 / 14,018 | 24.87 (23.76) | 26.10–28.90 | 0 (*Gypsy*-only) | 83.1 / 75.2 / 54.7 | Low |

#### Table S5. Multi-evidence prediction integration, final gene structure, functional annotation, and proteome BUSCO v5.8.3 (longest isoform)

- **Pre-EVM evidence & integration:** Integrating 7-tissue RNA-seq (HISAT2 + StringTie), Iso-Seq (90,535 merged / 48,790 splice-filtered transcripts), and 81,691 *L. potaninii* protein alignments in EviAnn predicted **52,579** genes (57,326 transcripts; BUSCO v5.8.3 fabales_odb12 96.6%); *ab initio* prediction via Helixer produced **64,623** gene models; EVidenceModeler (EVM, weights 10:1) integrated **67,021** initial loci (47,370 [70.7%] both + 5,482 [8.2%] EviAnn-only + 14,159 [21.1%] Helixer-only; 10 remaining boundary loci).

- **Final gene & structural accounting:** 67,021 EVM loci → **67,742** primary genes (65,006 retained, 1,791 revised, 945 new) and **83,898** transcripts (57,274 single-isoform; 10,468 multi-isoform). Mean gene length **3,767.7 bp** (median 2,786 bp), mean CDS length **1,215.9 bp** (median 1,005 bp), mean **5.12** exons/gene (median 3; 14,763 single-exon genes, 21.8%), mean exon length **310.5 bp** (median 156 bp), and mean intron length **503.2 bp** (median 215 bp); **67,107** (99.06%) complete ORFs and **42,387** (62.57%) with UTRs.

- **Combined functional annotation:** InterProScan v5.78-109.0 (**65,169** genes, 96.20%) combined with eggNOG-mapper v2.1.12 (**64,877** genes, 95.77%) annotated **66,436** primary genes (**98.07%**), spanning GO (**51,195**, 75.57%), Pfam (**61,099**, 90.19%), PANTHER (**61,306**, 90.50%), COG (**60,610**, 89.47%), InterPro (**59,733**, 88.18%), and KEGG (**19,694**, 29.07%); TE-derived flags: **2,284** high confidence (TEsorter REXdb + ≥0.5 CDS TE overlap) and **3,098** medium confidence.

| Lineage / Compartment | Stage | Complete (C) | Single-copy (S) | Duplicated (D) | Fragmented (F) | Missing (M) |
| --- | --- | --- | --- | --- | --- | --- |
| EviAnn pre-EVM fabales_odb12 (BUSCO v5.8.3) | Pre-EVM (52,579) | 96.6% | 12.2% (953) | 84.4% (6,621) | 0.4% (28) | 3.1% (241) |
| Whole proteome embryophyta_odb10 (BUSCO v5.8.3, 1,614) | EVM → Final | 98.8% → **99.6%** | 148 → 79 | 1,446 → 1,529 | 12 → 4 | 8 → 2 |
| Whole proteome fabales_odb12 (BUSCO v5.8.3, 7,843) | EVM → Final | 98.8% → **99.3%** | 549 → 322 | 7,197 → 7,463 | 23 → 10 | 74 → 48 |
| Subgenome A embryophyta / fabales | EVM → Final | 94.0→96.7% / 94.7→96.8% | — | — | — | — |
| Subgenome B embryophyta / fabales | EVM → Final | 94.3→97.5% / 95.7→97.5% | — | — | — | — |

#### Table S6. 20-locus structural curation benchmark of AnnoLens (GLM-5.3-flash) versus GSAman

| Locus | Category | Gene ID | EVM Jaccard | AnnoLens Jaccard | GSAman Jaccard | AnnoLens time (s) | GSAman time (s) |
| --- | --- | --- | --- | --- | --- | --- | --- |
| locus01 | busco_gap_merge | LdB03G021720 | 0.997 | 0.997 | 0.621 | 125.9 | 318.0 |
| locus02 | busco_gap_merge | LdA03G033790 | 0.881 | 0.881 | 0.789 | 138.9 | 210.0 |

| Locus | Category | Gene ID | EVM Jaccard | AnnoLens Jaccard | GSAman Jaccard | AnnoLens time (s) | GSAman time (s) |
|---|---|---|---|---|---|---|---|
| locus03 | busco_gap_truncated | LdA06G012930 | 0.942 | 0.993 | 0.993 | 30.2 | 180.0 |
| locus04 | busco_gap_truncated | LdA02G003820 | 0.566 | 0.566 | 0.828 | 30.7 | 108.0 |
| locus05 | busco_gap_truncated | LdB04G005550 | 0.560 | 0.891 | 0.891 | 25.1 | 228.0 |
| locus06 | busco_gap_noncanonical | LdB01G036710 | 0.531 | 0.531 | 0.531 | 25.9 | 222.0 |
| locus07 | busco_gap_frameshift | LdA06G009240 | 0.306 | 0.306 | 0.306 | 13.0 | 114.0 |
| locus08 | busco_gap_frameshift | LdB01G007000 | 0.730 | 0.730 | 0.730 | 17.3 | 42.0 |
| locus09 | extend | LdA08G003680 | 0.209 | 0.503 | 0.589 | 19.3 | 216.0 |
| locus10 | extend | LdA08G000750 | 0.620 | 0.999 | 0.999 | 11.6 | 96.0 |
| locus11 | extend | LdA06G008700 | 0.478 | 0.992 | 0.745 | 13.5 | 216.0 |
| locus12 | merge | LdA10G024570 | 0.935 | 0.994 | 0.994 | 14.9 | 162.0 |
| locus13 | merge | LdA03G027550 | 0.789 | 0.997 | 0.789 | 25.8 | 96.0 |
| locus14 | shorten_or_start | LdB10G009730 | 0.544 | 0.544 | 0.358 | 26.0 | 114.0 |
| locus15 | split | LdA01G010350 / LdA01G010360 | 0.533 | 0.541 | 0.533 | 20.6 | 180.0 |
| locus16 | split | LdA03G005580 / LdA03G005590 | 0.313 | 0.436 | 0.313 | 70.0 | 366.0 |
| locus17 | add_gene | LdA01G006810 | 0.000 | 0.998 | 0.998 | 133.6 | 174.0 |
| locus18 | add_gene | LdB07G002320 | 0.000 | 0.977 | 0.000 | 133.8 | 216.0 |
| locus19 | retain | LdB05G013950 | 0.649 | 0.649 | 0.649 | 10.9 | 42.0 |
| locus20 | genome_frameshift | LdA04G016530 | 0.171 | 0.171 | 0.171 | 11.4 | 138.0 |
| **Summary** | **Mean / Total / Median** | **8 vs. 2 wins (10 ties)** | **0.538** | **0.735** | **0.641** | **15.0 min (25.45 s)** | **57.3 min (177.0 s)** |

#### Table S7. Transposable element (EDTA) and tandem repeat (TRF) breakdown by subgenome

| Class | Subgenome A (bp) | Subgenome A (%) | Subgenome B (bp) | Subgenome B (%) |
|---|---|---|---|---|
| Total chromosome length | 710,259,535 | 100.00% | 532,583,511 | 100.00% |
| Total TEs | 437,986,223 | 61.67% | 282,161,606 | 52.98% |
| *LTR/Copia* | 142,217,548 | 20.02% | 78,747,943 | 14.79% |
| *LTR/Gypsy* | 166,642,978 | 23.46% | 105,733,093 | 19.85% |
| LTR/other | 30,570,935 | 4.30% | 16,769,934 | 3.15% |
| DNA (TIR, incl. MITE) | 43,055,274 | 6.06% | 33,072,060 | 6.21% |
| Helitron | 45,952,242 | 6.47% | 38,325,984 | 7.20% |
| LINE/SINE | 5,217,899 | 0.73% | 4,680,675 | 0.88% |
| other/unknown | 4,988,028 | 0.70% | 5,284,342 | 0.99% |
| Tandem repeats (TRF total) | 26,232,191 | 3.69% | 19,335,474 | 3.63% |
| Satellites (≥100 bp) | 9,748,973 (n = 25,120) | 1.37% | 7,000,743 (n = 19,146) | 1.31% |

#### Table S8. Collinear blocks and *Ks* distributions within and between *Lespedeza* subgenomes

| Comparison | Collinear blocks | Collinear pairs | 1:1 pairs ($Ks < 0.3$) | Mode *Ks* | Median *Ks* (<0.3) |
|---|---|---|---|---|---|
| LdA–LdB | 4,045 | 68,495 | 24,118 | 0.0375 | 0.0396 |
| LpA–LpB | 2,651 | 52,434 | 22,332 | 0.0325 | 0.0401 |
| LdA–LpA | 3,211 | 62,384 | 26,094 | 0.0025 | 0.0000 |

| Comparison | Collinear blocks | Collinear pairs | 1:1 pairs ($Ks < 0.3$) | Mode $Ks$ | Median $Ks$ (<0.3) |
| --- | --- | --- | --- | --- | --- |
| LdB–LpB | 3,127 | 62,047 | 26,248 | 0.0025 | 0.0000 |
| LdA–LpB | 3,154 | 58,013 | 23,136 | 0.0325 | 0.0398 |
| LdB–LpA | 3,122 | 57,408 | 22,723 | 0.0375 | 0.0398 |

#### Table S9. OrthoFinder orthogroup clustering, CAFE5 gene-family evolution, and dual-confirmed PAV/CNV summary

| Analysis | Scope | Summary |
| --- | --- | --- |
| OrthoFinder | 11 angiosperm tips | 349,681/375,495 genes (93.1%) clustered into 23,433 orthogroups; 10,916 shared across all tips; 528 single-copy orthogroups; inclusion rates: Ld A 98.1%, Ld B 98.4%, Lp A 98.8%, Lp B 99.1% |
| CAFE5 | 20,142 families ($\lambda = 0.0052$) | *Lespedeza* stem (+722 / −1,218; sig. +98 / −22); Ld A (+673 / −214; sig. +453 / −116); Ld B (+567 / −223; sig. +398 / −127); Lp A (+375 / −1,089; sig. +172 / −631); Lp B (+422 / −708; sig. +229 / −489) |
| Dual-confirmed CNV | Comparator relative to *L. davurica* | 153 absent (incl. chrA6 9-gene *HSP20* cluster LdA06G021030–021180, OR = 46, $P = 2 \times 10^{-12}$); 622 reduced (incl. 110 NB-ARC, OR = 11.6, $P = 6 \times 10^{-69}$); 385 gained |

#### Table S10. HiFi-verified large inversions (>1 Mb) relative to comparator

| Chromosome | *L. davurica* coordinates (bp) | *L. potaninii* coordinates (bp) | Length (bp) |
| --- | --- | --- | --- |
| chrA1 | 66,180,419–72,073,324 | 64,601,896–70,571,693 | 5,892,906 |
| chrA4 | 25,806,268–26,848,040 | 25,652,190–26,693,886 | 1,041,773 |
| chrA4 | 37,656,391–42,984,855 | 37,834,736–42,699,271 | 5,328,465 |
| chrA5 | 32,122,525–39,898,782 | 33,130,483–40,950,349 | 7,776,258 |
| chrB3 | 39,578,492–44,265,817 | 41,473,145–46,459,767 | 4,687,326 |
| chrB3 | 44,444,956–45,873,420 | 46,495,822–47,812,413 | 1,428,465 |
| chrB5 | 35,015,953–38,488,207 | 34,106,509–37,495,879 | 3,472,255 |
| chrA9 | 41,547,761–51,331,517 | 40,846,692–50,577,902 | 9,783,757 |

#### Table S11. Seven-tissue RNA-seq mapping, expressed genes, and A/B homeolog expression bias

| Tissue | Mapped reads (M) | Mapping rate (%) | Expressed A / B (TPM ≥ 1) | A-dominant / B-dominant / Balanced pairs | Binomial $P$ |
| --- | --- | --- | --- | --- | --- |
| Root (R) | 69.05 | 90.55% | 17,948 / 17,884 | 2,248 / 2,637 / 10,637 | $2.61 \times 10^{-8}$ |
| Stem (St) | 19.41 | 93.61% | 19,618 / 19,635 | 1,938 / 2,281 / 12,923 | $1.29 \times 10^{-7}$ |
| Leaf (L) | 24.10 | 95.74% | 17,938 / 17,869 | 1,786 / 2,163 / 11,667 | $1.98 \times 10^{-9}$ |
| Petiole (P) | 24.32 | 94.96% | 20,666 / 20,534 | 1,789 / 2,098 / 14,101 | $7.19 \times 10^{-7}$ |
| Flower (Fl) | 22.32 | 95.49% | 21,310 / 21,358 | 1,727 / 2,128 / 14,821 | $1.06 \times 10^{-10}$ |
| Fruit (Fr) | 23.72 | 92.65% | 14,431 / 14,302 | 2,122 / 2,345 / 8,116 | $8.48 \times 10^{-4}$ |

| Tissue | Mapped reads (M) | Mapping rate (%) | Expressed A / B (TPM $\geq$ 1) | A-dominant / B-dominant / Balanced pairs | Binomial $P$ |
| --- | --- | --- | --- | --- | --- |
| Seed (Se) | 25.36 | 92.54% | 19,807 / 19,866 | 2,015 / 2,414 / 12,873 | $2.03 \times 10^{-9}$ |
